# Complete C_4_ biochemical pathway installation confers field yield gains in transgenic rice

**DOI:** 10.64898/2026.12.21.775953

**Authors:** Florence Danila, Shuen-Fang Lo, Maria Ermakova, Kavya Yalamanchili, Kelly Chapman, Ding Yuan, Pravin Khambalkar, Su-May Yu, Susanne von Caemmerer, Robert Furbank

## Abstract

Engineering C_4_ photosynthesis into rice (*Oryza sativa* L.) offers a promising route to improving photosynthetic efficiency, water-use efficiency (WUE), and yield potential in this globally critical C_3_ cereal. We conducted a comprehensive physiological and agronomic characterisation of transgenic rice lines, which carry a complete C_4_ enzymatic complement (5s) with highly abundant NADP-dependent malic enzyme (NADP-ME) in bundle sheath chloroplasts (ME_BS_), relative to wildtype rice. 5sxME_BS_ plants produced up to 36% more seeds by weight than wildtype across two independent field seasons, accompanied by significant increases in plant height and shoot biomass. CO_2_ response curves revealed no measurable shift in CO_2_ compensation point in 5sxME_BS_ plants, indicating that the installed C_4_ biochemical pathway did not yet operate as a CO_2_ concentrating mechanism (CCM). However, transgenic lines exhibited faster stomatal opening kinetics and higher stomatal conductance during changes in irradiance. Faster stomatal opening kinetics resulted in lower intrinsic WUE under controlled conditions, yet time-integrated WUE inferred from carbon isotope discrimination (δ^13^C) was maintained under field conditions. Nitrogen-use efficiency, assessed through δ^15^N and leaf nitrogen content, was maintained at wildtype levels across all transgenic lines. These results indicated that faster stomatal regulation in 5sxME_BS_ plants provided improved biomass and grain yield. This work demonstrates that complete C_4_ pathway confers substantial agronomic benefit in rice under field conditions and identifies malate metabolism in guard cell as an important and previously underappreciated aspect in C_4_ engineering.

## INTRODUCTION

Global demand for staple food crops is projected to increase substantially over the coming decades, driven by population growth, shifting dietary patterns, and the mounting pressures of climate change on agricultural productivity (FAO 2026; Tilman et al. 2011). Rice (*Oryza sativa* L.) is a foundational caloric staple for more than half of the world’s population, yet as a C_3_ species it operates under inherent photosynthetic constraints that limit yield potential, particularly under high-light, high-temperature conditions increasingly prevalent in major production environments (Bernacchi and Cavanagh 2026). Improving the photosynthetic efficiency of rice, and with it, water-use efficiency (WUE), has therefore emerged as one of the most consequential targets in crop biotechnology (Zhu et al. 2010; Hibberd et al. 2008).

C_4_ plants achieve higher photosynthetic CO_2_ assimilation rates than C_3_ species by operating a biochemical CO_2_-concentrating mechanism (CCM) that increases CO_2_ availability at the site of carboxylation by ribulose-1,5-bisphosphate carboxylase/oxygenase (RuBisCO), thereby suppressing oxygenation reaction and photorespiration (Hatch 1987; von Caemmerer and Furbank 2003). CCM depends on the cooperative function of mesophyll and bundle sheath cells, where atmospheric CO_2_ is first hydrated to bicarbonate by carbonic anhydrase (CA) in the mesophyll cytoplasm, which is fixed by phosphoenolpyruvate carboxylase (PEPC) generating oxaloacetate. Oxaloacetate is reduced to malate by NADPH-dependent malate dehydrogenase (MDH), and the resulting malate is transported to bundle sheath cells where it is decarboxylated by NADP-dependent malic enzyme (NADP-ME) localised to the chloroplast, releasing CO_2_ for refixation by RuBisCO and generating NADPH to support the Calvin cycle. Resulting pyruvate returns to the mesophyll where it is regenerated as phosphoenolpyruvate by pyruvate orthophosphate dikinase (PPDK), completing the C_4_ cycle (Hatch and Slack 1966; Kanai and Edwards 1999). This spatial and biochemical compartmentalisation underpins the superior water-use and nitrogen-use efficiencies of C_4_ species. Because RuBisCO is already CO_2_-saturated, the plant can achieve the same or greater net carbon assimilation rate at a lower intercellular CO_2_ partial pressure (*C*_*i*_), which means stomata do not need to open as wide resulting to more carbon fixed per unit of water lost (Sage and Zhu 2011). Similarly, because CO_2_ is concentrated at RuBisCO’s active site, each RuBisCO molecule operates closer to its maximum catalytic rate and wastes fewer cycles on oxygenation. C_4_ plant can therefore achieve the same photosynthetic rate with significantly less RuBisCO protein and hence less leaf nitrogen invested in a single enzyme (Ghannoum et al. 2011; Sage and Pearcy 1987).

The prospect of introducing C_4_ photosynthesis into rice has motivated substantial international research efforts over the past two decades, most prominently through the C_4_ Rice Consortium (Hibberd et al. 2008; von Caemmerer et al. 2012; Wang et al. 2017; Ermakova et al. 2020b; Baccolini et al. 2026; Lin et al. 2020; Ermakova et al. 2020a). Conceptually, the engineering strategy requires not only the coordinated expression of all five key C_4_ enzymes (CA, PEPC, MDH, NADP-ME, and PPDK) but also their correct subcellular and cell-type–specific localisation to recapitulate the functional two-cell CCM (Leegood 2002; Miyao 2003). A landmark step towards assembling the full C_4_ enzymatic complement was achieved in our group using Golden Gate cloning to deliver all five core C_4_ pathway enzymes simultaneously in rice within a single multigene construct, with each enzyme independently driven by a distinct cell-type–specific promoter (Ermakova et al. 2020a). In this ‘5-enzyme stack’ line (hereafter 5s), the *Flaveria trinervia* GLYCINE DECARBOXYLASE P-SUBUNIT (*Ft*GLDP) promoter was used to direct maize NADP-ME (*Zm*ME) to the bundle sheath. However, despite successful *Zm*ME transcript accumulation, NADP-ME was not detectable in 5s plants, indicating that transcriptional output from the *Ft*GLDP promoter alone was insufficient to support stable protein accumulation in the rice cellular background. This bottleneck is particularly consequential because, without bundle sheath–localised NADP-ME, malate cannot be decarboxylated to increase CO_2_ partial pressure around RuBisCO and any CCM activity attributable to the upstream enzymatic steps is necessarily abrogated. A revised construct strategy that overcomes this bottleneck to provide high abundance of NADP-ME in the bundle sheath cells, together with the generation of crosses combining it with the full 5s enzymatic complement, and the first direct quantification of fluxes through all key steps of the C_4_ photosynthetic pathway in transgenic lines have been reported in a recent study from our group (Baccolini et al. 2026).

Here, we present a comprehensive physiological and agronomic characterisation of transgenic rice lines expressing the complete C_4_ enzymatic complement with high abundance of NADP-ME in the bundle sheath cells (Baccolini et al. 2026), alongside the parental 5s (Ermakova et al. 2020a) and designer TAL effector (dTALE)-synthetic TALE activated promoter (STAP)-driven ME lines (hereafter ME_BS_; Baccolini et al. 2026), relative to wildtype rice. To evaluate effects of the C_4_ pathway installation on photosynthesis and stomatal function, we performed gas-exchange analyses to assess carboxylation capacity, CCM activity, and dynamic stomatal responses to irradiance. To assess whether the functional C_4_ pathway conferred measurable improvements in resource-use efficiency at the whole-plant level, we utilised stable isotope analyses, including carbon isotope discrimination (δ^13^C) and nitrogen isotope composition (δ^15^N) alongside bulk leaf nitrogen content quantification, provide integrative proxies of whole-plant WUE and nitrogen-use efficiency (NUE), respectively. These physiological analyses are complemented by phenotyping and yield assessment of plants grown in controlled glasshouse conditions and in field conditions across two cropping seasons, providing an agronomic evaluation of rice engineering C_4_ pathway. Together, these data showed that complete C_4_ pathway installation confers yield gain in field-grown rice even without a measurable CCM.

## RESULTS

### Complete C_4_ pathway installation confers up to 36% yield gain in field-grown rice

To assess the agronomic performance of transgenic rice lines expressing C_4_ enzymes, we grew the ME_BS_, 5s, and 5sxME_BS_ lines alongside wildtype rice under both controlled glasshouse and open field conditions. Plant size for all transgenic lines was similar to wildtype at 9 days after germination (Figure 1A), indicating that neither the high NADP-ME abundance in bundle sheath cells nor the 5s enzymatic complement imposed any penalty on early vegetative development.

**Figure 1.**
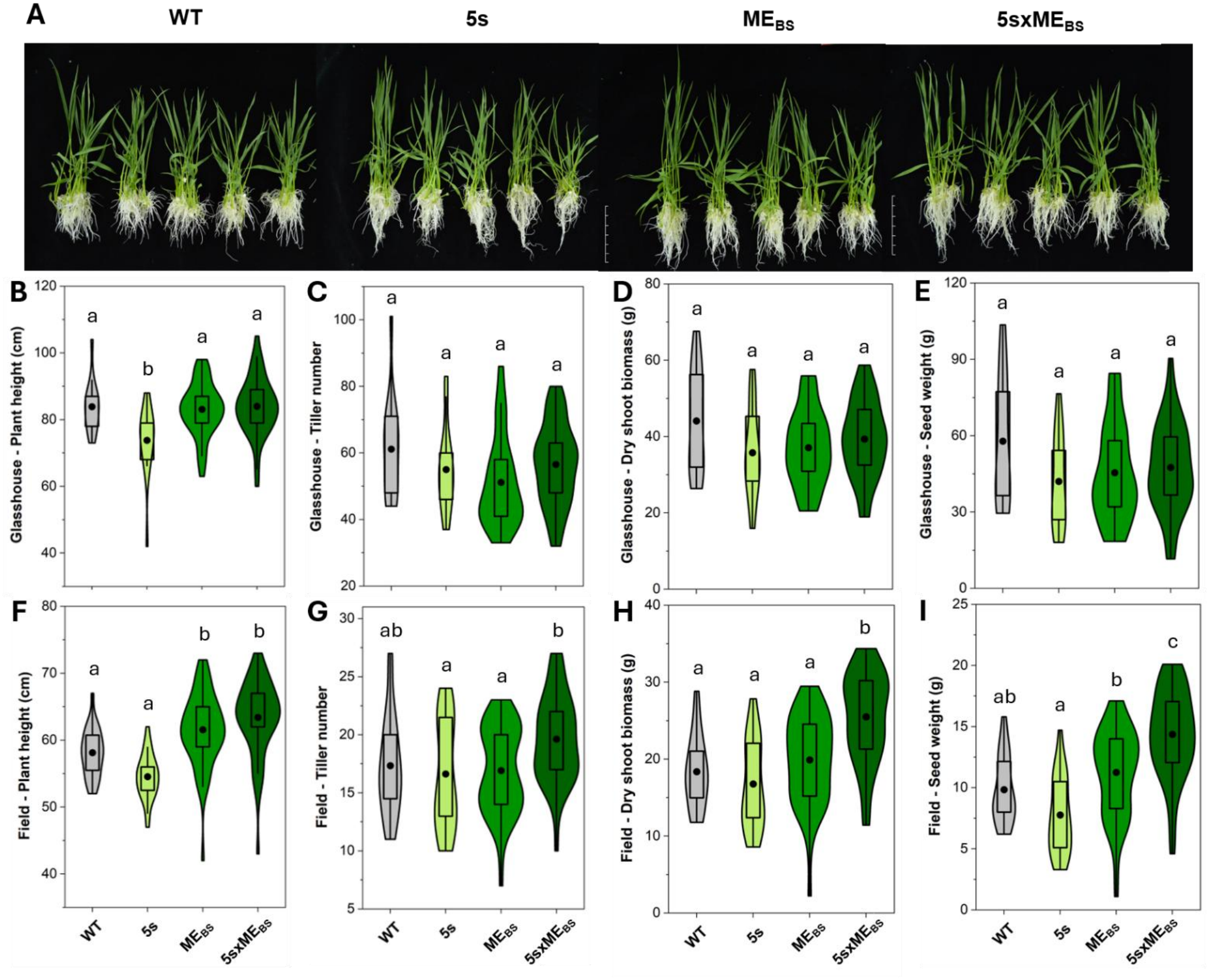
Phenotypic traits comparison of wildtype and transgenic rice lines. WT, wildtype; 5s, parental rice line expressing the five key C_4_ enzymes from maize (Ermakova et al. 2020a); ME_BS_, represents the three parental rice lines (line 1, 3 and 16) expressing high abundance of NADP-ME in the bundle sheath chloroplast; 5sxME_BS_, represents the corresponding crosses (line F, C and H) between the parental lines, respectively. (**A**) Plants at 9 days after germination. Plant height (**B, F**), tiller number (**C, G**), dry shoot biomass (**D, H**) and total filled seed weight (**E, I**) of plants grown in glasshouse (**B-E**) or field (**F-I**) conditions. Violin plots show the full data distribution with embedded box plots indicating mean, interquartile range, and whiskers extending to 1.5× the interquartile range, n = 15 to 48 biological replicates. Different letters above violin plots indicate significant differences among genotypes as determined by one-way ANOVA with Tukey’s HSD post-hoc test, P < 0.05. Independent field season measurements are provided in Figures S1 and S2.

Under glasshouse conditions, wildtype, ME_BS_, and 5sxME_BS_ plants reached similar height at maturity, whereas the parental 5s line was significantly shorter than all other genotypes (Figure 1B). Tiller number in all transgenic lines was not significantly different from wildtype (Figure 1C). Total dry shoot biomass in all transgenic lines was also similar to wildtype (Figure 1D). All transgenic lines produced similar total seed weight to wildtype (Figure 1E).

A markedly different pattern emerged under field conditions. Both ME_BS_ and 5sxME_BS_ were significantly taller than wildtype at maturity, while the 5s line remained comparable in height to wildtype (Figure 1F, Figures S1 and S2). Tiller number in all transgenic lines was not significantly different from wildtype (Figure 1G, Figures S1 and S2). Total dry shoot biomass was greater in 5sxME_BS_ compared to all other transgenic lines and wildtype (Figure 1H, Figures S1 and S2). Finally, 5sxME_BS_ plants produced significantly greater total seed weight per plant, with an average of 14.6 g pooled across two field seasons compared to 10.72 g in wildtype, representing up to 36% increase (Figure 1I, Figures S1 and S2). The weight of seeds produced by ME_BS_ (12.13 g) was also greater than wildtype, while 5s (9.44 g) was similar to wildtype (Figure 1I, Figures S1 and S2).

### C_4_ enzyme installation alters water-use efficiency without affecting nitrogen-use efficiency

In C_3_ plants, δ^13^C provides an integrative proxy of intrinsic WUE over the period of carbon assimilation, with less negative values indicating lower C_i_/C_a_ ratios and hence higher WUE (Farquhar et al. 1982; Farquhar et al. 1989), while δ^15^N and leaf nitrogen content together reflect the efficiency of nitrogen acquisition, assimilation, and internal cycling (Hogberg 1997). To assess whether C_4_ enzyme installation confers measurable improvements in WUE, we quantified carbon isotope discrimination (δ^13^C) and nitrogen isotope composition (δ^15^N) in both leaf and seed tissue from glasshouse-grown plants, and in leaf tissue from field-grown plants.

Under glasshouse conditions, the ME_BS_ lines had more negative leaf δ^13^C than the 5s line while wildtype and 5sxME_BS_ did not differ from other lines and between each other (Figure 2A). ME_BS_ seeds also had significantly more negative δ^13^C than seeds of 5s and 5sxME_BS_, while wildtype and 5sxME_BS_ again did not differ between each other (Figure 2B). Neither leaf nor seed δ^15^N differed significantly among genotypes under glasshouse conditions (Figure 2C, D), nor did leaf nitrogen content (Figure 2E).

**Figure 2.**
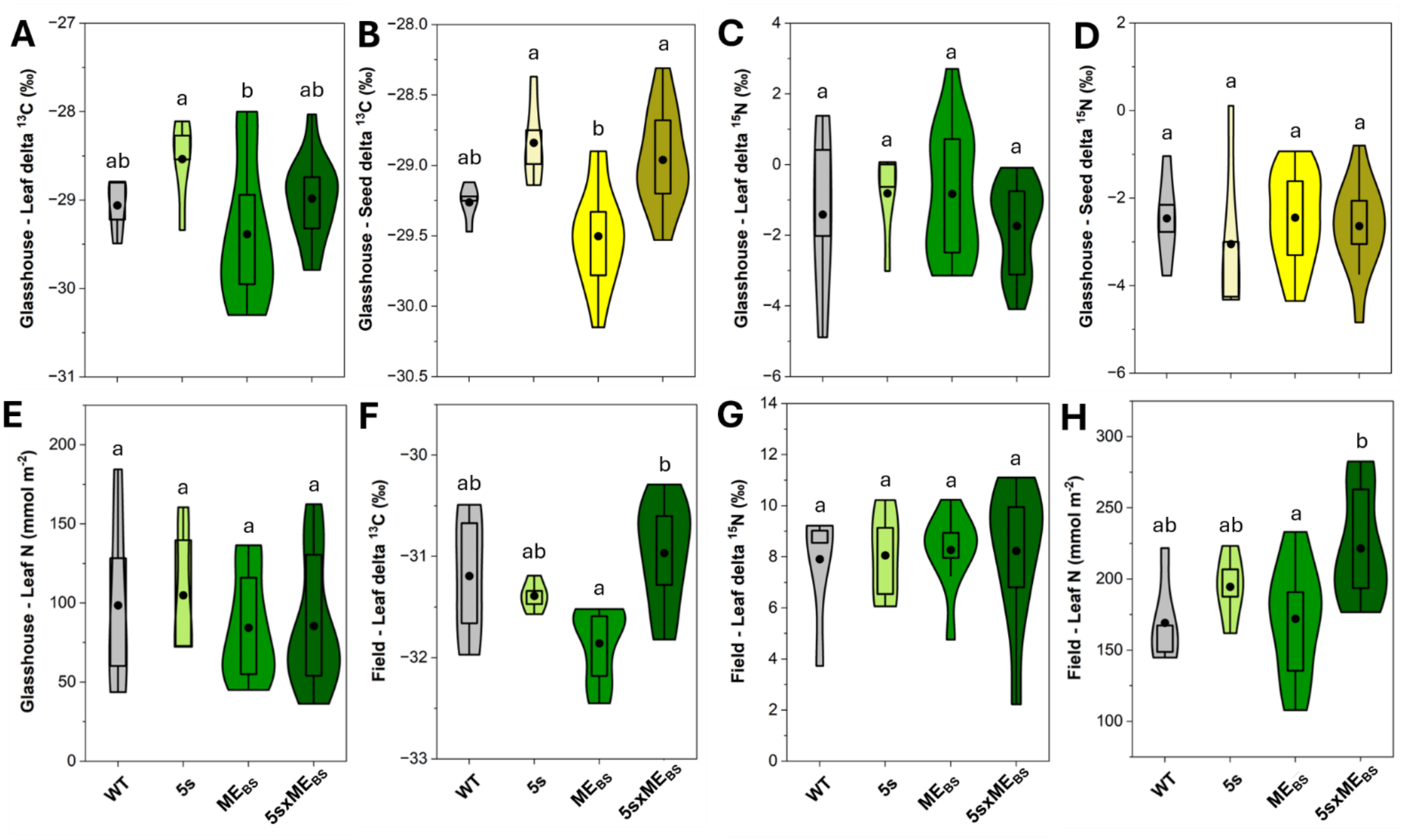
Carbon and nitrogen isotope composition and leaf nitrogen content in wildtype and transgenic rice lines grown under glasshouse and field conditions. WT, wildtype; 5s, parental rice line expressing the five key C_4_ enzymes from maize (Ermakova et al. 2020a); ME_BS_, represents the three parental rice lines (line 1, 3 and 16) expressing high abundance of NADP-ME in the bundle sheath chloroplast; 5sxME_BS_, represents the corresponding crosses (line F, C and H) between the parental lines, respectively. **(A)** Leaf δ^13^C and **(B)** seed δ^13^C from glasshouse-grown plants. **(C)** Leaf δ^15^N and **(D)** seed δ^15^N from glasshouse-grown plants. **(E)** Leaf nitrogen content from glasshouse-grown plants. **(F)** Leaf δ^13^C, **(G)** leaf δ^15^N, and **(H)** leaf nitrogen content from field-grown plants. All measurements were performed on five biological replicates per genotype per environment. Violin plots show the full data distribution with embedded box plots indicating mean, interquartile range, and whiskers extending to 1.5× the interquartile range. Different letters above violin plots indicate significant differences among genotypes as determined by one-way ANOVA with Tukey’s HSD post-hoc test, P < 0.05. Glasshouse seed isotope data shown in yellow tones for visual distinction from leaf data.

Under field conditions, the ME_BS_ line again had more negative leaf δ^13^C compared to the 5sxME_BS_ lines, while 5sxME_BS_ did not differ from wildtype (Figure 2F). This indicates that under field conditions, the full five-enzyme C_4_ complement mitigates less efficient time-integrated WUE caused by bundle sheath NADP-ME alone. Field leaf δ^15^N did not differ significantly among genotypes (Figure 2G), and substantially higher δ^15^N values observed in field-grown relative to glasshouse-grown plants across all genotypes, approximately +6–9‰ versus −1 to −3‰ (Figure 2C, G), are consistent with the well-documented enrichment of soil-derived nitrogen in ^15^N relative to synthetic fertiliser nitrogen used under glasshouse conditions and reflect differences in nitrogen source between environments rather than genotypic differences in NUE. The 5sxME_BS_ lines had greater leaf nitrogen content per unit area than ME_BS_ but did not differ from wildtype (Figure 2H).

### NADP-ME activity in transgenic rice lines did not shift leaf δ^13^C towards C_4_ values

While high abundance of NADP-ME in bundle sheath cells of ME_BS_ and 5sxME_BS_ lines was confirmed, NADP-ME activity has not been assessed. To identify how NADP-ME activity and leaf δ^13^C of transgenic rice plants compared to C_4_ species, we plotted leaf δ^13^C against NADP-ME activity for all transgenic lines alongside maize and sorghum (Figure 3).

**Figure 3.**
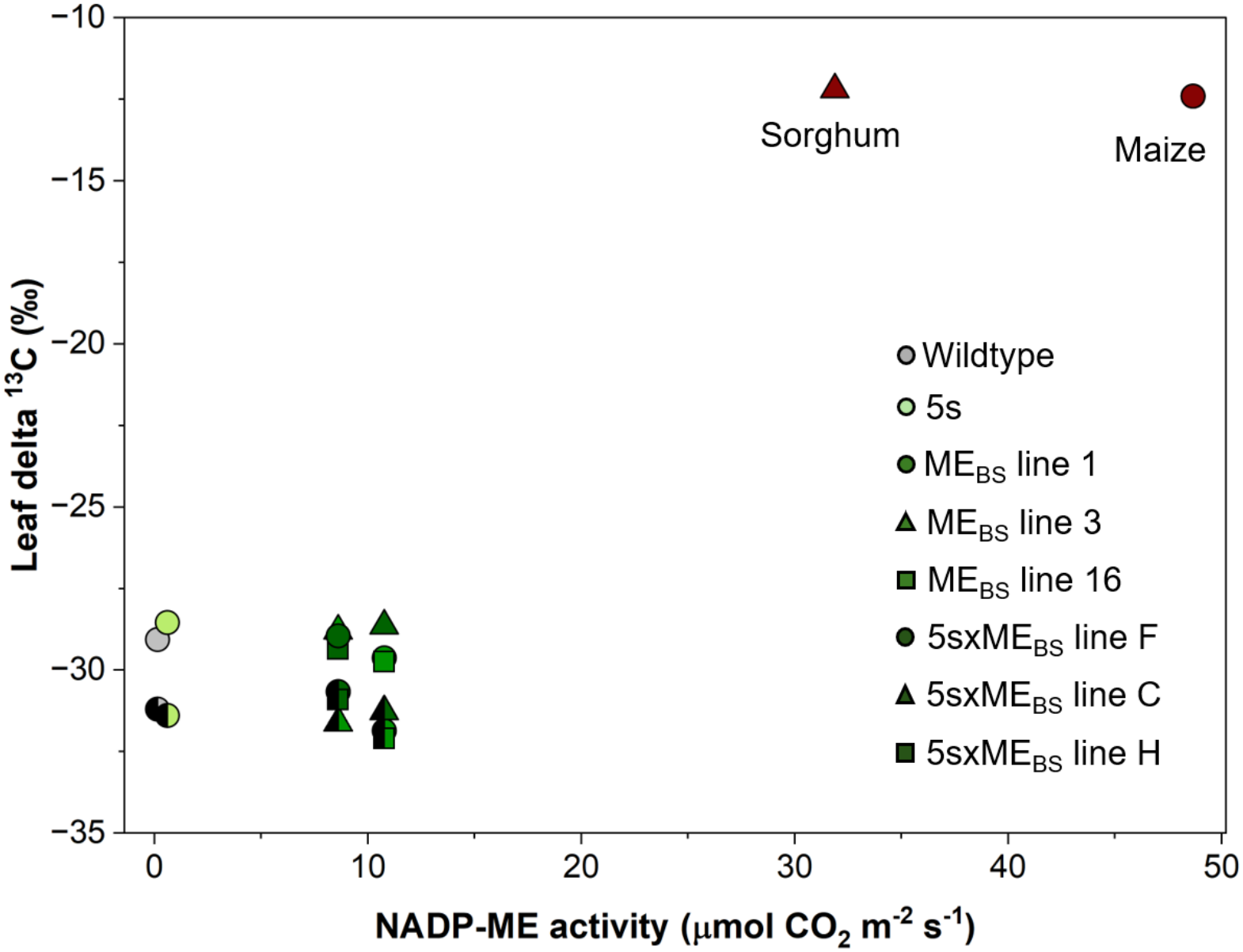
Relationship between leaf δ^13^C and NADP-ME activity in transgenic rice lines, wildtype rice and C_4_ species, sorghum and maize. WT, wildtype; 5s, parental rice line expressing the five key C_4_ enzymes from maize (Ermakova et al. 2020a); ME_BS_, parental rice lines expressing high abundance of NADP-ME in the bundle sheath chloroplast; 5sxME_BS_, corresponding crosses between the parental lines. Solid-filled markers correspond to glasshouse-grown plants and half-filled markers correspond to field-grown plants. Each marker represents the mean value, n = 3 to 5 biological replicates. Leaf δ^13^C values for sorghum and maize are adapted from Cousins et al (2008). NADP-ME activity for sorghum is adapted from Baccolini et al (2026) while NADP-ME activity for maize is adapted from Ermakova et al (2020a). Plot inspired after Byrd et al. (1992).

Wildtype rice and the parental 5s line showed near-zero NADP-ME activity and leaf δ^13^C values in the range of −29 to −31‰, typical of C_3_ photosynthesis (Figure 3). In contrast, all three ME_BS_ lines and all three 5sxME_BS_ lines showed measurable NADP-ME activity of approximately 8–12 µmol CO_2_ m^−2^ s^−1^ in line with NADP-ME enzyme accumulation in bundle sheath chloroplasts (Figure S3). However, the leaf δ^13^C values of all ME_BS_ and 5sxME_BS_ lines remained within the C_3_ range, showing no shift towards less negative values typical for C_4_ species, maize and sorghum (Figure 3).

### A-C_i_ curves support C_3_-type photosynthetic biochemistry in transgenic rice plants

To evaluate whether functional C_4_ pathway improves photosynthesis in rice, we measured CO_2_ response curves of CO_2_ assimilation (*A–C*_*i*_) in wildtype, transgenic parental lines 5s and ME_BS_, and crosses under saturating light. Initial slope of the *A–C*_*i*_ curves and the CO_2_ compensation point, which is the CO_2_ partial pressure at which photosynthesis equals CO_2_-releasing processes like respiration and photorespiration, should reveal the emergence of CCM activity (von Caemmerer and Furbank 2003). *A–C*_*i*_ curves were similar between all genotypes (Figure 4A), with similar A_max_ or maximum rate of photosynthesis values (Figure 4B), CO_2_ compensation points (Figure 4C), and initial slopes (Figure 4D), indicating that installed C_4_ pathway did not alter the biochemical capacity for CO_2_ fixation.

**Figure 4.**
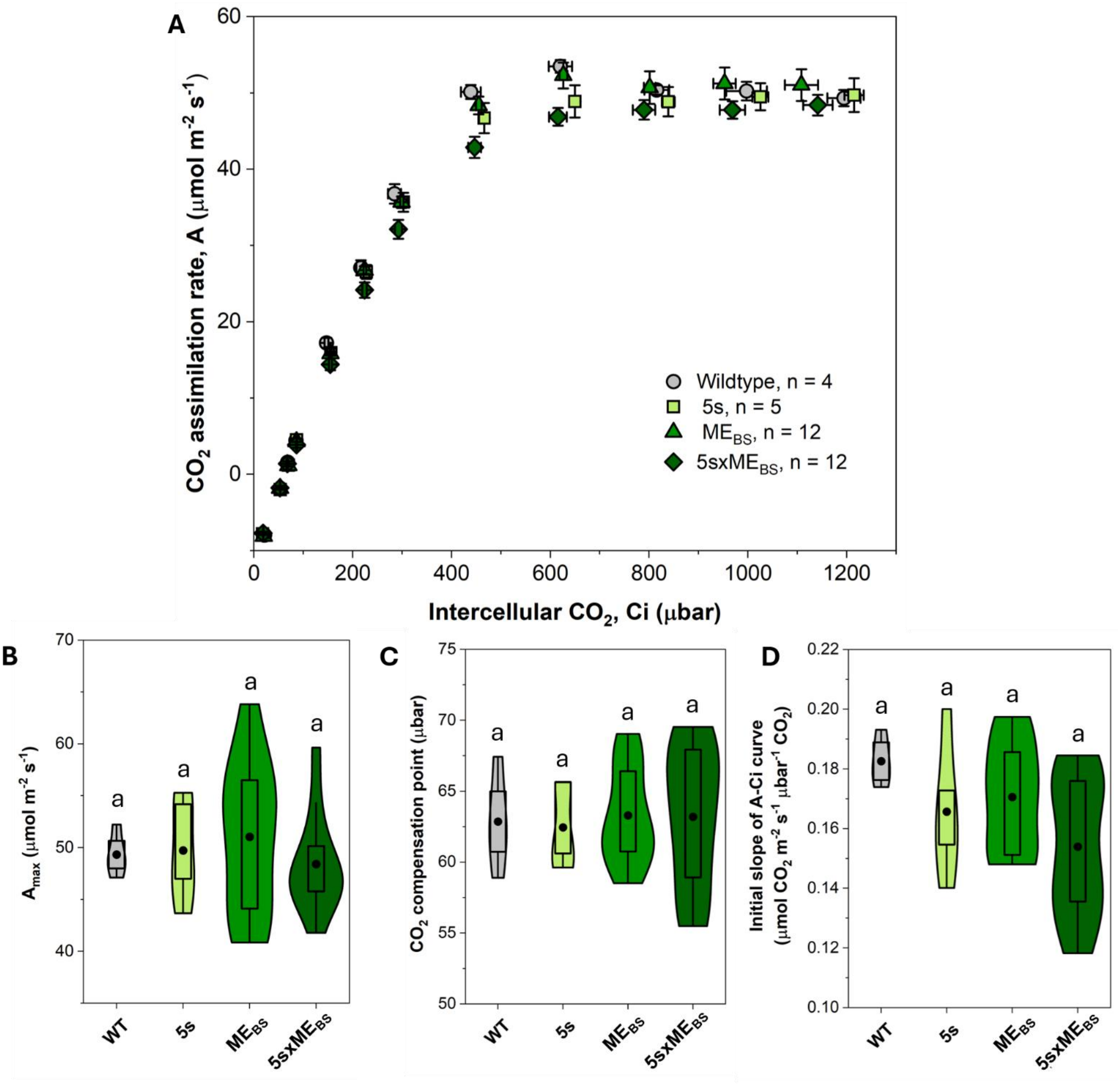
Net CO_2_ assimilation rates (*A*) of glasshouse-grown wildtype and transgenic rice lines over a range of intercellular CO_2_ partial pressures (*C*_*i*_). WT, wildtype; 5s, parental rice line expressing the five key C_4_ enzymes from maize (Ermakova et al. 2020a); ME_BS_, represents the three parental rice lines (line 1, 3 and 16) expressing high abundance of NADP-ME in the bundle sheath chloroplast; 5sxME_BS_, represents the corresponding crosses (line F, C and H) between the parental lines, respectively. Measurements were made on the youngest fully expanded leaf at saturating photosynthetic photon flux density (PPFD) of 1500 µmol m^−2^ s^−1^, leaf temperature of 25°C, and 21% O_2_ concentration. (**A**) A-Ci curves. Individual datapoints for all plants are provided in Figure S4. (**B**) A_max_ or maximum rates of photosynthesis from the *A-C*_*i*_ curves. (**C**) CO_2_ compensation points from the *A-C*_*i*_ curves. (**D**) Initial slopes of the *A-C*_*i*_ curves. Violin plots show the full data distribution with embedded box plots indicating mean, interquartile range, and whiskers extending to 1.5× the interquartile range, n = 4 to 12 biological replicates. Different letters above violin plots indicate significant differences among genotypes as determined by one-way ANOVA with Tukey’s HSD post-hoc test, P < 0.05.

### C_4_ enzyme installation alters stomatal function

Next, we investigated whether changes in stomatal function could be responsible for the increased biomass and yield of 5sxME_BS_ lines. Immunolocalisation of NADP-ME on leaf cross sections revealed higher NADP-ME abundance in the guard cells of 5sxME_BS_ compared to wildtype, where NADP-ME signal was absent or at background levels (Figure 5A). The *ZjPCK* promoter driving dTALE1 expression in ME_BS_ has been shown to be active in guard cells in addition to bundle sheath cells (Danila et al. 2022). Given the established role of malate as a key osmolyte and signalling metabolite in guard cell function (Mimata et al. 2022; Hedrich et al. 1994; Silva-Alvim et al. 2026), NADP-ME accumulation in guard cells has the potential to alter malate turnover and availability, with direct consequences for stomatal aperture regulation and dynamics (Laporte et al. 2002).

**Figure 5.**
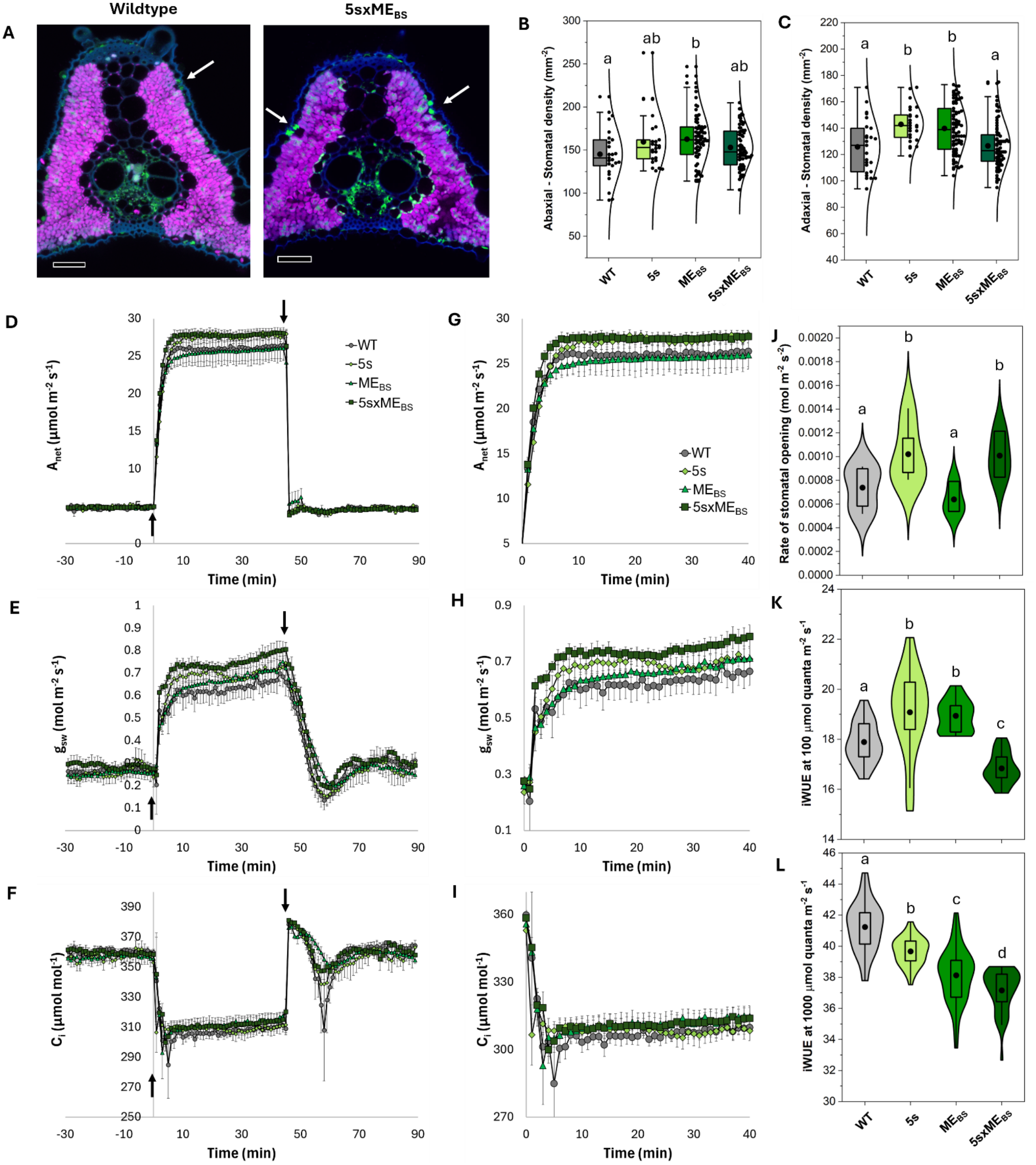
Stomatal anatomy, dynamics, and intrinsic water-use efficiency in wildtype and transgenic rice lines. WT, wildtype; 5s, parental rice line expressing the five key C_4_ enzymes from maize (Ermakova et al. 2020a); ME_BS_, represents the three parental rice lines (line 1, 3 and 16) expressing high abundance of NADP-ME in the bundle sheath chloroplast; 5sxME_BS_, represents the corresponding crosses (line F, C and H) between the parental lines, respectively. (**A**) Confocal microscopy images of leaf cross sections from wildtype and 5sxME_BS_ showing NADP-ME localisation (green) in guard cells (white arrows). Chloroplasts are in magenta and cell wall in blue. Bars = 20 µm. (**B, C**) Stomatal density on the abaxial (**B**) and adaxial (**C**) leaf surfaces. Five images were captured per leaf surface from five biological replicates per line per genotype. Individual data points are shown as filled circles. (**D-F**) Time-course of net CO_2_ assimilation rate (*A*_*net*_; **D**), stomatal conductance (*g*_*sw*_; **E**), and intercellular CO_2_ partial pressure (*C*_*i*_; **F**) in response to a stepwise increase in irradiance from 100 to 1000 µmol quanta m^-2^ s^-1^ (upward arrow) and back to 100 µmol quanta m^-2^ s^-1^ (downward arrow). Ambient CO_2_ concentration and leaf to air vapour pressure were maintained at 400 µmol mol^-1^ and 10 mbar, respectively. Leaf temperature was maintained at 25°C. (**G-I**) Subset of **D-F** showing the first 40 minutes following irradiance increase from 100 to 1000 µmol quanta m^-2^ s^-1^. Each data point represents the mean of 4 to 12 biological replicates per genotype. (**J**) Rate of stomatal opening calculated from the initial linear phase of *g*_*sw*_ increase following the low-to-high light transition in **E**. (**K-L**) Intrinsic water use efficiency (iWUE = A_net_/g_sw_) calculated at steady-state under low irradiance (100 µmol quanta m^-2^ s^-1^) (**K**) and high irradiance (1000 µmol quanta m^-2^ s^-1^) (**L**). Violin plots show the full data distribution with embedded box plots indicating mean, interquartile range, and whiskers extending to 1.5× the interquartile range. Different letters above violin plots indicate significant differences among genotypes as determined by one-way ANOVA with Tukey’s HSD post-hoc test, P < 0.05.

Stomatal density differed significantly among genotypes on both leaf surfaces. On the abaxial surface, the ME_BS_ line showed significantly higher stomatal density than wildtype, while 5sxME_BS_ was similar to wildtype (Figure 5B). On the adaxial surface, both ME_BS_ and 5s showed significantly higher stomatal density than wildtype and 5sxME_BS_, the latter being similar to wildtype (Figure 5C). These results indicate that NADP-ME expression in bundle sheath chloroplasts, in the absence of the full C_4_ enzymatic complement, is associated with increased stomatal density on both leaf surfaces, whereas the combination of full C_4_ enzymatic complement with functional NADP-ME in 5sxME_BS_ restores stomatal density to wildtype levels.

To assess stomatal responses to changes in environment, we monitored CO_2_ assimilation rate (A_net_), stomatal conductance (g_sw_), and intercellular CO_2_ partial pressure (C_i_) during a stepwise increase from low to high irradiance followed by a return to low irradiance (Figure 5D–F). Upon the low-high irradiance transition, all genotypes showed a rapid and comparable increase in A_net_ (Figure 5G). g_sw_ raised progressively following the irradiance increase across all genotypes, with transgenic lines reaching higher maximum g_sw_ values (5sxME_BS_ > ME_BS_ and 5s) than wildtype (Figure 5H), consistent with their higher stomatal densities (Figure 5B-C). C_i_ dropped sharply upon the irradiance increase as photosynthetic demand exceeded stomatal supply (Figure 5I), then gradually recovered as stomata opened, before rising again upon the transition back to low irradiance as photosynthetic demand decreased (Figure 5F), following the dynamics expected for C_3_-type stomatal behaviour.

Quantification of the rate of stomatal opening revealed that 5s and 5sxME_BS_ opened their stomata significantly faster than wildtype and ME_BS_ in response to the irradiance increase (Figure 5J), suggesting that the five-enzyme C_4_ complement is a primary driver of faster stomatal responses. iWUE, calculated as the ratio between A_net_ and g_sw_, was irradiance-dependent and differed markedly between genotypes. At low irradiance (100 µmol quanta m^−2^ s^−1^), 5s and ME_BS_ showed significantly higher iWUE than wildtype, while 5sxME_BS_ showed significantly lower iWUE than all other genotypes (Figure 5K). Lower iWUE in 5sxME_BS_ at low irradiance may reflect a disproportionate increase in g_sw_ relative to carbon gain under sub-saturating irradiance, potentially driven by the combination of faster stomatal opening kinetics inherited from the 5s parent and higher g_sw_ associated with ME_BS_. At high irradiance (1000 µmol quanta m^−2^ s^−1^), iWUE declined progressively from wildtype through 5s and ME_BS_ to 5sxME_BS_ (Figure 5L).

## DISCUSSION

Engineering C_4_ photosynthesis into the C_3_ rice has long been proposed as a route to substantially improving yield potential, WUE, and NUE in one of the world’s most important food crops (Hibberd et al. 2008; von Caemmerer et al. 2012). A central bottleneck in this endeavour has been the failure to accumulate functional NADP-ME protein in bundle sheath chloroplasts, the decarboxylation step without which the C_4_ CCM cannot operate (Ermakova et al. 2020a). Using a dTALE-STAP transcriptional amplification strategy driven by the bundle sheath- and guard cell-active *ZjPCK* promoter (Danila et al. 2022), we recently reported stable NADP-ME protein accumulation at high levels in bundle sheath chloroplasts of rice (Baccolini et al. 2026). By crossing the resulting ME_BS_ line with the five-C_4_ enzyme 5s line of Ermakova et al. (2020a), we generated plants carrying the complete C_4_ enzymatic complement with functional bundle sheath NADP-ME. Here, we subjected both parental and cross lines to comprehensive physiological and agronomic characterisation. Our results reveal up to 36% yield gain in 5sxME_BS_ plants under field conditions, alongside a remodelling of stomatal function, and WUE that implicates guard cell malate metabolism.

### Functional NADP-ME in bundle sheath chloroplasts does not establish a measurable CCM

Despite the successful accumulation of NADP-ME protein in bundle sheath chloroplasts, A–C_i_ response curves revealed no measurable shift in CO_2_ compensation point or initial slope in any transgenic line relative to wildtype, indicating that the installed enzymatic complement does not operate as a complete CCM capable of concentrating CO_2_ at RuBisCO. This finding is consistent with the broader consensus that enzymatic installation alone is unlikely to be sufficient to establish a fully functional C_4_ CCM in a C_3_ background (Leegood 2002; Sage and Sage 2009) and aligns with the metabolic flux data reported in Baccolini et al. (2026), which demonstrate measurable C_4_ organic acid cycle flux in these lines without evidence of CO_2_ concentrating activity at RuBisCO.

A critical anatomical constraint underlying this limitation is that the vein spacing in the transgenic rice lines remains characteristic of C_3_ leaves, with the large interveinal distances typical of rice rather than the reduced vein spacing that characterises C_4_ leaves and places every mesophyll cell in close proximity to a bundle sheath cell (Ermakova et al. 2020b). In C_4_ plants, the high vein density, often described as Kranz anatomy, ensures that the diffusion path between mesophyll and bundle sheath cells is short and that virtually all mesophyll-fixed carbon can be efficiently channelled to the bundle sheath for decarboxylation (Hatch 1987). In the transgenic rice lines characterised here, C_4_ photosynthetic pathway activity is therefore necessarily confined to the mesophyll and bundle sheath cells immediately surrounding the vasculature, leaving the large proportion of mesophyll cells distal to the veins operating as conventional C_3_ tissue (Baccolini et al. 2026). This spatial confinement means that even if the enzymatic steps within the perivascular C_4_ module operate efficiently, the contribution of this localised C_4_ cycle to whole-leaf CO_2_ fixation is diluted by the dominant C_3_ activity of the distal mesophyll, precluding any detectable shift in the whole-leaf A–C_i_ response. This interpretation is further supported by the carbon flux quantification in Baccolini et al. (2026), which demonstrates that while C_4_ organic acid cycle activity is measurable in these lines, it represents a minor fraction of total leaf carbon flux, consistent with its restriction to the perivascular tissue.

The quantitative gap between the NADP-ME activity achieved in the transgenic lines and that of natural C_4_ species underscores the magnitude of this limitation. Plotting leaf δ^13^C against NADP-ME activity across all genotypes reveals a striking discontinuity between the transgenic rice lines and the C_4_ reference species, maize and sorghum (Figure 3). All ME_BS_ and 5sxME_BS_ lines showed NADP-ME activities of approximately 8–12 µmol CO_2_ m^−2^ s^−1^, three- to five-fold lower than sorghum (∼30 µmol CO_2_ m^−2^ s^−1^) and maize (∼48 µmol CO_2_ m^−2^ s^−1^), respectively (Baccolini et al. 2026; Ermakova et al. 2020a), while their leaf δ^13^C values remained in the C_3_ range (∼−28.5 to −32‰), far from the ∼−12‰ characteristic of these C_4_ species (Cousins et al. 2008). Critically, no positive relationship between NADP-ME activity and leaf δ^13^C was apparent within the transgenic lines, indicating that even at the higher end of the activity range achieved, the C_4_ flux is insufficient to drive a detectable ^13^C enrichment at the whole-leaf level.

Several additional non-mutually exclusive factors may further limit CCM activity in the current transgenic rice lines. First, even within the perivascular bundle sheath cells, the decarboxylation capacity may remain insufficient relative to the rate of malate import from adjacent mesophyll cells to generate a meaningful CO_2_ gradient at the bundle sheath chloroplast. Second, the symplastic conductance between mesophyll and bundle sheath cells in rice may not be calibrated to support the directional, high-flux metabolite exchange required for CCM function, a constraint increasingly recognised as a key non-enzymatic barrier to C_4_ engineering in C_3_ backgrounds (Danila et al. 2016; Schreier et al. 2026). Third, even if CO_2_ were released by NADP-ME in the bundle sheath, its retention at RuBisCO would be compromised by back-diffusion into the mesophyll in the absence of the suberised bundle sheath cell wall that restricts CO_2_ leakage in true C_4_ leaves (Danila et al. 2021). Taken together, these considerations suggest that achieving a measurable CO_2_ concentrating effect in rice will require engineering beyond the enzymatic layer, encompassing modification of leaf vein density, plasmodesmata conductance, and the bundle sheath diffusion barrier.

### Guard cell NADP-ME expression reshapes stomatal dynamics and water-use efficiency

One of the most striking and mechanistically informative findings of this study is the altered stomatal phenotype of the transgenic lines. The confocal imaging data demonstrate significantly higher NADP-ME accumulation in guard cells of 5sxME_BS_ relative to wildtype, providing a direct cellular basis for the altered stomatal behaviour observed in this line. Guard cells are metabolically highly active cells in which malate plays a dual role, as an osmolyte driving stomatal opening accumulated as a counterion for potassium influx, and as a feedback signal promoting stomatal closure via apoplastic anion channel activation (Vavasseur and Raghavendra 2005; Araújo et al. 2011; Hedrich et al. 1994; Outlaw and Lowry 1977). NADP-ME activity in guard cells would therefore be expected to accelerate malate decarboxylation, depleting the malate pool and perturbing both the osmotic driving force for stomatal opening and the feedback signal for closure (Laporte et al. 2002). This interpretation is consistent with the accelerated stomatal opening kinetics observed in 5sxME_BS_ and the parental 5s line, the higher maximum g_sw_ reached by all transgenic lines under high light, and the whole-leaf malate data reported in Baccolini et al. (2026).

The irradiance-dependent reduction in intrinsic WUE (iWUE) across transgenic lines, most pronounced in 5sxME_BS_ at both low and high irradiance, is a direct consequence of stomatal conductance increasing beyond that required to accommodate assimilation rate. At low irradiance, where photosynthesis is light-limited and carbon demand is relatively modest, the faster stomatal opening driven by guard cell malate depletion in 5sxME_BS_ results in g_sw_ disproportionate to carbon gain, reducing iWUE below wildtype. At high irradiance, the higher maximum g_sw_ of all transgenic lines similarly exceeds the increase in *A*, producing a progressive reduction in iWUE from wildtype through 5s and ME_BS_ to 5sxME_BS_. That the reduction in iWUE is most severe in 5sxME_BS_, which carries both the full C_4_ enzymatic complement and guard cell NADP-ME, suggests an additive effect of altered guard cell malate metabolism and the broader metabolic changes associated with the five-enzyme C_4_ complement on stomatal regulation.

Importantly, however, the iWUE measured under controlled gas exchange conditions does not straightforwardly predict whole-plant, time-integrated WUE under field conditions, where plants experience fluctuating irradiance, temperature, humidity, and soil water availability across the full growing season. The δ^13^C data provide this time-integrated perspective and reveal a more nuanced picture, where under field conditions, 5sxME_BS_ showed significantly less negative leaf δ^13^C than ME_BS_, indicating higher time-integrated WUE in the cross relative to the ME_BS_ parent. This genotypic difference in δ^13^C is not attributable to NADP-ME-driven CCM activity. The absence of any positive relationship between NADP-ME activity and δ^13^C within the transgenic lines (Figure 3) confirms that the isotopic differences among genotypes reflect differences in stomatal regulation rather than differences in photosynthetic carbon isotope fractionation at RuBisCO. This apparent paradox of lower iWUE but higher time-integrated WUE may be resolved by considering that faster stomatal opening kinetics in 5sxME_BS_ allows more rapid exploitation of transient high-light periods for carbon gain, while faster closure upon light reduction limits unnecessary water loss. In dynamic natural light environments, the ability to track light flecks rapidly with both photosynthetic induction and stomatal opening is increasingly recognised as a determinant of whole-plant carbon gain and WUE that is not captured by steady-state gas exchange measurements (Lawson and Blatt 2014; McAusland et al. 2016). The faster stomatal kinetics of 5sxME_BS_, while reducing steady state iWUE, may therefore confer a net WUE benefit under the fluctuating light conditions characteristic of field environments, contributing alongside the enhanced photosynthetic capacity to the yield gains observed in the field.

### Environment-dependent yield benefits of complete C_4_ pathway installation

The most agronomically significant finding of this study is the 36% greater total seed weight of 5sxME_BS_ plants relative to wildtype under field conditions, accompanied by significant increases in plant height, tiller number, and dry shoot biomass. That these yield benefits were not observed under glasshouse conditions, where all genotypes performed comparably, underscores the importance of field evaluation for assessing the agronomic consequences of C_4_ pathway engineering, and suggests that the phenotypic advantages of 5sxME_BS_ are contingent on the environmental complexity of field production. Several aspects of the field environment may be relevant. For instance, field-grown plants experience substantially higher and more variable irradiance than glasshouse-grown plants, conditions under which the faster stomatal opening kinetics and potentially enhanced photosynthetic capacity of 5sxME_BS_ would be most advantageous. Additionally, field plants are exposed to periodic water and nutrient limitation, conditions under which any improvement in resource-use efficiency, even modest, could translate into disproportionate yield benefits through improved canopy-level carbon and nitrogen economy. Also, the longer growing seasons and greater cumulative radiation interception in the field provide more opportunity for the small but consistent leaf-level advantages of the transgenic lines to compound into measurable differences in biomass and yield.

The observation that neither the parental 5s line nor ME_BS_ alone showed comparable yield benefits to the cross is particularly informative. It indicates that neither the full five-enzyme C_4_ complement without functional bundle sheath NADP-ME, nor functional NADP-ME alone, is sufficient to confer substantial yield advantage, rather, it is the combination of both that is required. This strongly implies a synergistic interaction between the upstream C_4_ carboxylation enzymes and the decarboxylation capacity provided by bundle sheath NADP-ME, consistent with the expectation that partial pathway installation without the complete enzymatic cycle cannot support meaningful net carbon flux enhancement. While we have not demonstrated a fully operational CCM as the proximate mechanism of yield improvement, the yield data nonetheless provide compelling evidence that complete C_4_ pathway installation, including functional NADP-ME, reshapes carbon and nitrogen economy in a manner sufficient to confer substantial agronomic benefit under realistic production conditions.

### Nitrogen-use efficiency is maintained but not enhanced

In contrast to the WUE-related findings, neither δ^15^N nor bulk leaf N content differed significantly among genotypes under either glasshouse or field conditions, indicating that C_4_ enzyme installation does not measurably improve NUE as reflected by these integrative proxies. This outcome is perhaps unsurprising when considered in the context of the anatomical constraints discussed above. In C_4_ plants, the principal NUE advantage over C_3_ arises from the ability to maintain high photosynthetic rates with substantially less RuBisCO, since CO_2_ concentration at the enzyme’s active site reduces the investment of leaf nitrogen in this single protein, which can account for up to 25% of total leaf nitrogen in C_3_ species (Sage and Zhu 2011). However, realising this benefit in the transgenic rice lines characterised here faces a fundamental structural barrier. The large interveinal distances characteristic of C_3_ rice leaves mean that the vast majority of mesophyll cells, those distal to the vasculature, remain spatially disconnected from the perivascular C_4_ enzymatic module and continue to operate as conventional C_3_ tissue (Ermakova et al. 2020b; Baccolini et al. 2026). These distal mesophyll cells retain their full complement of C_3_ RuBisCO, and since they represent the dominant fraction of photosynthetically active leaf tissue, the whole-leaf nitrogen economy remains overwhelmingly determined by C_3_ metabolism. Put plainly, the nitrogen cost of RuBisCO cannot be reduced until the C_4_ cycle operates across the full leaf mesophyll rather than being confined to a narrow perivascular band, and that in turn requires both a substantial reduction in vein spacing to bring every mesophyll cell within diffusion distance of a bundle sheath cell, and a concurrent downregulation of RuBisCO in the mesophyll cells that are incorporated into the C_4_ module. Until both of these conditions are met, improvements in NUE detectable by δ^15^N or leaf N content are unlikely to emerge regardless of the enzymatic complement installed.

The maintenance of NUE at wildtype levels is nonetheless reassuring from an agronomic standpoint, confirming that the metabolic burden of expressing and maintaining the five C_4_ enzymes does not impose a detectable nitrogen cost on the plant. The absence of a nitrogen penalty, combined with the significant yield gains observed in 5sxME_BS_ under field conditions, suggests that the enhanced productivity of this line is achieved through improved carbon economy rather than increased nitrogen investment. This is a favourable outcome from a resource-use perspective even in the absence of a measurable NUE improvement. Future iterations of C_4_ engineering that achieve the necessary reduction in vein spacing, potentially through manipulation of the developmental regulators controlling vascular patterning in grass leaves (Lo et al. 2022), alongside targeted downregulation of mesophyll RuBisCO, may be expected to show the improvements in δ^15^N and leaf N content consistent with more efficient RuBisCO nitrogen utilisation that the current enzymatic installation alone cannot deliver.

### Implications and future directions

This study represents a significant step forward in the long-standing goal of engineering C_4_ photosynthesis into rice. The resolution of the NADP-ME protein accumulation bottleneck using the dTALE-STAP amplification system, combined with the 36% field yield gain in plants carrying the complete enzymatic complement, demonstrates that the agronomic potential of C_4_ pathway installation can be realised even in the absence of a fully operational CCM. The unanticipated role of guard cell NADP-ME expression in reshaping stomatal dynamics and WUE highlights the importance of considering the full spatial expression domain of promoters used in C_4_ engineering constructs. In this regard, a further design consideration concerns the potential guard cell activity of the *Panicum miliaceum* PEPC promoter (*PmPEPC*) used to drive *ZmPEPC* expression in the 5s construct (Figure S5A; Ermakova et al. 2020a). Gupta et al. (2020) characterised this promoter class as conferring mesophyll cell-specific expression across multiple C_4_ grass species; however, the full expression domain of the *PmPEPC* promoter in transgenic rice, including potential activity in guard cells, has not been directly characterised. This is relevant because PEPC is well established as an important enzyme in guard cell metabolism, where it contributes to malate biosynthesis as a counterion for potassium influx during stomatal opening (Asai et al. 2000; Cousins et al. 2007). If the *PmPEPC* promoter drives even low-level *ZmPEPC* expression in guard cells of the 5s line, the resulting enhancement of malate biosynthesis could promote wider stomatal apertures and faster opening kinetics, consistent with the accelerated stomatal opening observed in both the 5s and 5sxME_BS_ lines and providing a parallel mechanistic explanation for the shared stomatal phenotype of the two lines despite their different enzymatic complements. This hypothesis warrants direct testing through guard cell-specific proteomic or transcriptomic analysis of the 5s lines and systematic characterisation of the *PmPEPC* promoter expression domain in rice. More broadly, these findings highlight guard cell promoter activity as an underappreciated but consequential variable in C_4_ engineering construct design. Future construct designs would benefit from systematic screening of candidate promoters for guard cell activity prior to deployment, using available guard cell transcriptomic resources from rice (Zha et al. 2023) as reference frameworks to predict and avoid unintended off-target expression in stomatal guard cells.

The physiological and agronomic framework established in this study, in combination with the metabolic flux data reported in Baccolini et al. (2026), provides a comprehensive multi-scale baseline against which future engineering iterations can be evaluated. Critically, the 36% field yield gain demonstrated here in the absence of measurable CCM activity offers compelling evidence that substantial agronomic benefit in rice is achievable through C_4_ pathway installation under realistic production conditions and raises the prospect that further advances in leaf anatomical engineering, once achieved, could deliver yield improvements of still greater magnitude.

## MATERIALS AND METHODS

### Plant materials

Experiments were carried out using wildtype rice (*Oryza sativa spp. Japonica*) cv. Kitaake and transgenic rice lines generated in this background. Homozygous parental lines, 5 stack line 29 (5s) and rice line expressing functional NADP-dependent malic enzyme protein stably accumulated in bundle sheath chloroplasts (ME_BS_), have been described previously (Baccolini et al. 2026; Ermakova et al. 2020a). Specifically, the parental 5s line, ME_BS_ line 1, 3 and 16, corresponding 5sxME_BS_ line F, C and H, and null wildtype were used. Molecular background of the 5sxME_BS_ line F and H are provided in Figures S3 and S5. Molecular background of the 5sxME_BS_ line C was described in Baccolini et al (2026).

### Plant growth conditions

For the glasshouse experiment, plants were grown between November 2022 - March 2023 in Canberra, Australia under a growth temperature maintained at 28_o_C and 22°C during day and night, respectively. Thirty seeds per genotype were germinated on ½ MS medium for 14 days before transplanting to 30 cell trays filled with soil mix composed of 80% peat/10% perlite/10% vermiculite (pH 5.6-5.8) and 5 g/L slow-release fertiliser (Osmocote, Evergreen Garden Care, Australia). After seven days, 15 plants per genotype were individually transferred to a 5 L PVC pot filled with soil mix. Pots were arranged in the glasshouse based on randomised complete block design (RBCD). All pots were kept at field water capacity.

For the field experiment, plants were grown in Agricultural Experiment Station of National Chung Hsing University at Wufeng, Taichung, Taiwan. Field trials were performed across two consecutive years, one between August - November 2024 and one between July – October 2025. About 50 seeds per genotype were germinated on ½ MS medium for seven days before transplanting onto hydroponics. At 16 days after imbibition, 18 plants per genotype per plot were directly transplanted to the field (24.0784° N, 120.7179° E). Each plot has a 3 x 6 format with 25 cm x 25 cm distance between plants. The field experiment was conducted using a RCBD with two replicate plots per genotype. Rice plants were grown under conventional irrigation conditions. The field was maintained at a water depth of 1–5 cm until the active tillering stage (25–35 days after transplanting), followed by a drainage period of 5–10 days. The field was subsequently reflooded and maintained at a water depth of 3–10 cm until the milk stage. Fertilisers were applied at rates of 134, 72 and 48 kg ha^−1^ per cropping season for nitrogen (N), phosphorus (P) and potassium (K), respectively (Lo et al. 2020).

### Phenotyping and yield traits

Plant height, number of tillers, dry shoot biomass, and total seed weight per plant were recorded at physiological maturity from both glasshouse- and field-grown plants (79 to 92 days after seed imbibition). For glasshouse experiments, 15 individual plants per genotype were used. Shoot material was dried at 60°C prior to biomass determination. For each field trial, 12 individual plants per genotype were sampled from each replicate plot at physiological maturity, excluding those in the two outermost columns to minimise border effects. This resulted in a total of 24 plants per genotype per cropping season. All measurements were taken on a per-plant basis, and total seed weight was recorded as the combined weight of all filled grains per individual plant following threshing and air-drying.

### Isotope composition measurements

Seeds from glasshouse-grown plants and youngest fully expanded leaves from glasshouse-grown plants and field Season 2 plants were harvested, oven-dried at 60°C, weighed, and ground to a fine powder in a mill. Carbon and nitrogen isotope compositions (δ^13^C and δ^15^N) were determined by isotope ratio mass spectrometry and expressed relative to Vienna Pee Dee Belemnite (VPDB) and atmospheric nitrogen (AIR-N_2_), respectively (Ghannoum et al. 2002). Leaf nitrogen content (mmol m^−2^) was determined by multiplying percent nitrogen content by leaf mass per area.

### NADP-ME immunolocalisation and activity assay

For fluorescent immunodetection of NADP-ME, leaf tissue was cut directly into fixative solution (4% paraformaldehyde, 0.2% glutaraldehyde, 0.01% Tween-20, 25 mM sodium phosphate buffer, pH 7.2) and vacuum-infiltrated until the tissue sank. Tissues were transferred into fresh fixative solution and incubated for 3– 4h at 4 °C. After rinsing in 25 mM sodium phosphate buffer, thin leaf sections were hand-cut using a razor blade and placed into blocking solution (20 mM of 2-amino-2-(hydroxymethyl)-1,3propanediol, 154 mM of NaCl, 0.1% Tween 20, 3% dried milk powder). Sections were incubated overnight with *Zm*ME antibody in blocking solution (1:100 dilution; Sonawane et al. 2018). For visualisation, sections were incubated with 1:200 dilution AlexaFluor 488-conjugated goat anti-rabbit antibody (A-11070; Thermo Fisher Scientific, Waltham, Massachusetts, US) for 2 h in the dark and treated for 5 min with 0.05% calcofluor white to stain cell walls. Sections were examined with an LSM780 UV-NLO (Zeiss, Oberkochen, Germany) confocal microscope and fluorescence signal was collected at 546–600 nm for Alexa Fluor 488 (excitation 488 nm), 434–445 nm for cell walls (excitation 405 nm) and 650– 742 nm for chlorophyll autofluorescence (excitation 633 nm). Images were processed using ImageJ software (National Institutes of Health). The activity of NADP-ME was measured *in vitro* on leaf extracts from frozen leaf disc of about 0.7 cm^2^ following Pengelly *et al*. (2012).

### Gas exchange and stomatal dynamics measurements

All gas exchange measurements were made on the youngest fully expanded leaf of mid-tillering plants using a LI-6800 portable photosynthesis system (LI-COR Biosciences, USA). CO_2_ response curves of CO_2_ assimilation rate were measured at a leaf temperature of 25 °C, irradiance 1500 µmol quanta m^−2^ s^−1^, relative humidity of 55%, 21% O_2_ and varying reference CO_2_ concentration (0, 50, 75, 100, 200, 300, 400, 600, 800, 1000, 1200, 1400 µmol mol^−1^). For stomatal dynamics measurement, leaves were first equilibrated at a photon irradiance of 100 µmol quanta m^-2^ s^-1^ for 30 min. The photon irradiance was then increased to 1000 µmol quanta m^-2^ s^-1^ for 45 mins and then returned to 100 µmol quanta m^-2^ s^-1^ for another 45 mins. Values were logged every minute. During the experimental run, leaf chamber CO_2_ and humidity were maintained at 400 µmol mol^−1^and between 55 to 75%, respectively and leaf temperature was maintained at 25 °C. This resulted in constant leaf to air vapour pressure of approximately 10 mbar.

### Determination of stomatal numbers

After gas exchange measurements, silicone rubber impressions were taken of the abaxial and adaxial leaf surfaces with dental impression material (Xantopren VL plus, Heraeus Kulzer, Dormagen, Germany) in accordance with the method described by Pengelly et al. (2011). The impressions were used to make positives with clear nail varnish spread onto microscope slides. Stomata were visualised under a Nikon Eclipse 50i upright microscope (Nikon Instruments) and counted from five different fields of view per leaf. Stomatal density was determined by counting the number of stomata per mm leaf area. Leaves from five individual plants per line per genotype were measured.

### Statistics and reproducibility

One-way ANOVA and Tukey post hoc test for the pairwise comparisons of means (α = 0.05) were applied to all leaf traits determined in the study using OriginPro 2026b software (OriginLab Corp., Northampton, MA). At least three biological replicates were used for each genotype for each measurement. At least ten sets of plants were grown for various experiments.

## ACKNOWLEDGEMENTS

The authors thank Robert Sharwood for the gifts of antibodies. The authors thank the Australian Plant Phenomics Facility supported under the National Collaborative Research Infrastructure Strategy of the Australian Government and acknowledge the instruments and expertise of Microscopy Australia at the Centre for Advanced Microscopy, Australian National University, enabled by NCRIS, university, and state government support. This work was funded by grants from the Bill & Melinda Gates Foundation to the University of Oxford - OPP1129902 (C_4_ Rice Phase III) and INV-002970 (C_4_ Rice Phase IV). This work was financially supported in part by the Advanced Plant and Food Crop Biotechnology Center from The Featured Areas Research Center Program within the framework of the Higher Education Sprout Project by the Ministry of Education (MOE) in Taiwan.

## AUTHOR CONTRIBUTIONS

FD generated the crosses and carried out molecular analysis and glasshouse trials together with KY, KC, DY and PK. ME generated the parental lines. SFL carried out the field trials. SvC and RF supervised FD, ME, KY, KC, DY and PK. SMY supervised SFL. FD wrote the first draft of the manuscript. All authors contributed to the final version of the manuscript.

## REFERENCES

Araújo WL, Fernie AR, Nunes-Nesi A (2011) Control of stomatal aperture. Plant Signal Behav 6 (9):1305–1311. doi:10.4161/psb.6.9.16425

Asai N, Nakajima N, Tamaoki M, Kamada H, Kondo N (2000) Role of malate synthesis mediated by phosphoenolpyruvate carboxylase in guard cells in the regulation of stomatal movement. Plant and Cell Physiology 41 (1):10–15. doi:10.1093/pcp/41.1.10

Baccolini C, Arrivault S, Danila F, Ermakova M, Ishihara H, Feil R, Yalamanchili K, Langdale JA, von Caemmerer S, Furbank RT, Stitt M, Lunn JE (2026) C4 photosynthetic pathway fluxes in transgenic rice plants. Nature Plants. doi:10.1038/s41477-026-02430-5

Bernacchi CJ, Cavanagh AP (2026) Photosynthetic responses to rising CO2 and temperature: mechanisms, models, and field evidence. Global Change Biology 32 (9):e71076. doi:10.1111/gcb.71076

Byrd GT, Brown RH, Bouton JH, Bassett CL, Black CC (1992) Degree of C4 photosynthesis in C4 and C3-C4 Flaveria species and their hybrids : I. CO2 assimilation and metabolism and activities of phosphoenolpyruvate carboxylase and NADP-malic enzyme. Plant Physiology 100 (2):939–946. doi:10.1104/pp.100.2.939

Cousins AB, Badger MR, von Caemmerer S (2008) C4 photosynthetic isotope exchange in NAD-ME- and NADP-ME-type grasses. Journal of Experimental Botany 59 (7):1695–1703. doi:10.1093/jxb/ern001

Cousins AB, Baroli I, Badger MR, Ivakov A, Lea PJ, Leegood RC, von Caemmerer S (2007) The role of phosphoenolpyruvate carboxylase during C4 photosynthetic isotope exchange and stomatal conductance. Plant Physiol 145 (3):1006–1017. doi:10.1104/pp.107.103390

Danila F, Schreiber T, Ermakova M, Hua L, Vlad D, Lo S-F, Chen Y-S, Lambret-Frotte J, Hermanns AS, Athmer B, von Caemmerer S, Yu S-M, Hibberd JM, Tissier A, Furbank RT, Kelly S, Langdale JA (2022) A single promoter-TALE system for tissue-specific and tuneable expression of multiple genes in rice. Plant Biotechnology Journal 20 (9):1786–1806. doi:10.1111/pbi.13864

Danila FR, Quick WP, White RG, Furbank RT, von Caemmerer S (2016) The metabolite pathway between bundle sheath and mesophyll: quantification of plasmodesmata in leaves of C3 and C4 monocots. The Plant Cell 28 (6):1461–1471. doi:10.1105/tpc.16.00155

Danila FR, Thakur V, Chatterjee J, Bala S, Coe RA, Acebron K, Furbank RT, von Caemmerer S, Quick WP (2021) Bundle sheath suberisation is required for C4 photosynthesis in a Setaria viridis mutant. Communications Biology 4 (1):254. doi:10.1038/s42003-021-01772-4

Ermakova M, Arrivault S, Giuliani R, Danila F, Alonso-Cantabrana H, Vlad D, Ishihara H, Feil R, Guenther M, Borghi GL, Covshoff S, Ludwig M, Cousins AB, Langdale JA, Kelly S, Lunn JE, Stitt M, von Caemmerer S, Furbank RT (2020a) Installation of C4 photosynthetic pathway enzymes in rice using a single construct. Plant Biotechnology Journal 19(3):575–588. doi:10.1111/pbi.13487

Ermakova M, Danila FR, Furbank RT, von Caemmerer S (2020b) On the road to C4 rice: advances and perspectives. The Plant Journal 101 (4):940–950. doi:10.1111/tpj.14562

FAO I, UNICEF, WFP and WHO (2026) The State of Food Security and Nutrition in the World 2026 – Understanding and addressing the high cost of a healthy diet. FAO, IFAD, UNICEF, WFP and WHO, Rome, Italy. doi:10.4060/cd8306en

Farquhar G, O’Leary M, Berry J (1982) On the relationship between carbon isotope discrimination and the intercellular carbon dioxide concentration in leaves. Australian Journal of Plant Physiology 9 (2):121–137. doi:10.1071/pp9820121

Farquhar GD, Ehleringer JR, Hubick KT (1989) Carbon isotope discrimination and photosynthesis. Annual Review of Plant Physiology and Plant Molecular Biology 40 (1):503–537. doi:10.1146/annurev.pp.40.060189.002443

Ghannoum O, Caemmerer Sv, Conroy JP (2002) The effect of drought on plant water use efficiency of nine NAD-ME and nine NADP-ME Australian C4 grasses. Functional Plant Biology 29 (11):1337–1348. doi:10.1071/FP02056

Ghannoum O, Evans JR, von Caemmerer S (2011) Chapter 8 Nitrogen and water use efficiency of C4 plants. In: Raghavendra AS, Sage RF (eds) C4 photosynthesis and related CO2 concentrating mechanisms. Springer Netherlands, Dordrecht, pp 129–146. doi:10.1007/978-90-481-9407-0_8

Gupta SD, Levey M, Schulze S, Karki S, Emmerling J, Streubel M, Gowik U, Paul Quick W, Westhoff P (2020) The C4Ppc promoters of many C4 grass species share a common regulatory mechanism for gene expression in the mesophyll cell. The Plant Journal 101 (1):204–216. doi:10.1111/tpj.14532

Hatch MD (1987) C4 photosynthesis: a unique blend of modified biochemistry, anatomy and ultrastructure. Biochimica et Biophysica Acta (BBA) - Reviews on Bioenergetics 895 (2):81–106. doi:10.1016/S0304-4173(87)80009-5

Hatch MD, Slack CR (1966) Photosynthesis by sugar-cane leaves: A new carboxylation reaction and the pathway of sugar formation. Biochemical Journal 101 (1):103–111

Hedrich R, Marten I, Lohse G, Dietrich P, Winter H, Lohaus G, Heldt H-W (1994) Malate-sensitive anion channels enable guard cells to sense changes in the ambient CO2 concentration. The Plant Journal 6 (5):741–748. doi:10.1046/j.1365-313X.1994.6050741.x

Hibberd JM, Sheehy JE, Langdale JA (2008) Using C4 photosynthesis to increase the yield of rice—rationale and feasibility. Current Opinion in Plant Biology 11 (2):228–231. doi:10.1016/j.pbi.2007.11.002

Hogberg P (1997) Tansley Review No. 95 15N natural abundance in soil-plant systems. New Phytologist 137 (2):179–203. doi:10.1046/j.1469-8137.1997.00808.x

Kanai R, Edwards GE (1999) The biochemistry of C4 photosynthesis. In: Sage RF, Monson RK (eds) C4 plant biology. Academic Press, London., pp 49–87

Laporte MM, Shen B, Tarczynski MC (2002) Engineering for drought avoidance: expression of maize NADP-malic enzyme in tobacco results in altered stomatal function. Journal of Experimental Botany 53 (369):699–705. doi:10.1093/jexbot/53.369.699

Lawson T, Blatt MR (2014) Stomatal size, speed, and responsiveness impact on photosynthesis and water use efficiency. Plant Physiol 164 (4):1556–1570. doi:10.1104/pp.114.237107

Leegood RC (2002) C4 photosynthesis: principles of CO2 concentration and prospects for its introduction into C3 plants. Journal of Experimental Botany 53 (369):581–590. doi:10.1093/jexbot/53.369.581

Lin H, Arrivault S, Coe RA, Karki S, Covshoff S, Bagunu E, Lunn JE, Stitt M, Furbank RT, Hibberd JM, Quick WP (2020) A partial C4 photosynthetic biochemical pathway in rice. Frontiers in Plant Science 11 (1581). doi:10.3389/fpls.2020.564463

Lo S-F, Cheng M-L, Hsing Y-iC, Chen Y-S, Lee K-W, Hong Y-F, Hsiao Y, Hsiao A-S, Chen P-J, Wong L-I, Chen N-C, Reuzeau C, Ho T-HD, Yu S-M (2020) Rice Big Grain 1 promotes cell division to enhance organ development, stress tolerance and grain yield. Plant Biotechnology Journal 18 (9):1969–1983. doi:10.1111/pbi.13357

Lo SF, Chatterjee J, Biswal AK, Liu IL, Chang YP, Chen PJ, Wanchana S, Elmido-Mabilangan A, Nepomuceno RA, Bandyopadhyay A, Hsing YI, Quick WP (2022) Closer vein spacing by ectopic expression of nucleotide-binding and leucine-rich repeat proteins in rice leaves. Plant Cell Reports 41 (2):319–335. doi:10.1007/s00299-021-02810-5

McAusland L, Vialet-Chabrand S, Davey P, Baker NR, Brendel O, Lawson T (2016) Effects of kinetics of light-induced stomatal responses on photosynthesis and water-use efficiency. New Phytologist 211 (4):1209–1220. doi:10.1111/nph.14000

Mimata Y, Munemasa S, Akter F, Jahan I, Nakamura T, Nakamura Y, Murata Y (2022) Malate induces stomatal closure via a receptor-like kinase GHR1- and reactive oxygen species-dependent pathway in Arabidopsis thaliana. Bioscience, Biotechnology, and Biochemistry 86 (10):1362–1367. doi:10.1093/bbb/zbac122

Miyao M (2003) Molecular evolution and genetic engineering of C4 photosynthetic enzymes. Journal of Experimental Botany 54 (381):179–189. doi:10.1093/jxb/erg026

Outlaw WH, Lowry OH (1977) Organic acid and potassium accumulation in guard cells during stomatal opening. Proc Natl Acad Sci U S A 74 (10):4434–4438. doi:10.1073/pnas.74.10.4434

Pengelly JJL, Kwasny S, Bala S, Evans JR, Voznesenskaya EV, Koteyeva NK, Edwards GE, Furbank RT, von Caemmerer S (2011) Functional analysis of corn husk photosynthesis. Plant Physiology 156 (2):503–513. doi:10.1104/pp.111.176495 %J Plant Physiology

Pengelly JJL, Tan J, Furbank RT, von Caemmerer S (2012) Antisense reduction of NADP-malic enzyme in Flaveria bidentis reduces flow of CO2 through the C4 cycle. Plant Physiology 160 (2):1070–1080. doi:10.1104/pp.112.203240 %J Plant Physiology

Sage RF, Pearcy RW (1987) The nitrogen use efficiency of C3 and C4 plants: II. Leaf nitrogen effects on the gas exchange characteristics of Chenopodium album (L.) and Amaranthus retroflexus (L.). Plant physiology 84 (3):959–963. doi:10.1104/pp.84.3.959

Sage RF, Zhu X-G (2011) Exploiting the engine of C4 photosynthesis. Journal of Experimental Botany 62 (9):2989–3000. doi:10.1093/jxb/err179

Sage TL, Sage RF (2009) The functional anatomy of rice leaves: implications for refixation of photorespiratory CO2 and efforts to engineer C4 photosynthesis into rice. Plant and Cell Physiology 50 (4):756–772. doi:10.1093/pcp/pcp033

Schreier TB, Balahadia CP, Danila FR (2026) Cell-to-cell connectivity: a future target for crop improvement. Journal of Experimental Botany 77 (3):697–713. doi:10.1093/jxb/eraf497

Silva-Alvim FAL, Piro L, Santelia D, Blatt MR (2026) Guard cell starch and malate metabolism facilitate stomatal opening in response to low CO2. New Phytologist 249 (1):189–197. doi:10.1111/nph.70639

Sonawane BV, Sharwood RE, Whitney S, Ghannoum O (2018) Shade compromises the photosynthetic efficiency of NADP-ME less than that of PEP-CK and NAD-ME C4 grasses. Journal of Experimental Botany 69 (12):3053–3068. doi:10.1093/jxb/ery129

Tilman D, Balzer C, Hill J, Befort BL (2011) Global food demand and the sustainable intensification of agriculture. Proceedings of the National Academy of Sciences 108 (50):20260–20264. doi:doi:10.1073/pnas.1116437108

Vavasseur A, Raghavendra AS (2005) Guard cell metabolism and CO2 sensing. New Phytologist 165 (3):665–682. doi:10.1111/j.1469-8137.2004.01276.x

von Caemmerer S, Furbank R (2003) The C4 pathway: an efficient CO2 pump. Photosynthesis Research 77 (2-3):191–207. doi:10.1023/a:1025830019591

von Caemmerer S, Quick WP, Furbank RT (2012) The development of C4 rice: current progress and future challenges. Science 336 (6089):1671–1672. doi:10.1126/science.1220177

Wang P, Khoshravesh R, Karki S, Tapia R, Balahadia CP, Bandyopadhyay A, Quick WP, Furbank RT, Sage TL, Langdale JA (2017) Re-creation of a key step in the evolutionary switch from C3 to C4 leaf anatomy. Current Biology 27 (21):3278–3287

Zha W, Li C, Wu Y, Chen J, Li S, Sun M, Wu B, Shi S, Liu K, Xu H, Li P, Liu K, Yang G, Chen Z, Xu D, Zhou L, You A (2023) Single-cell RNA sequencing of leaf sheath cells reveals the mechanism of rice resistance to brown planthopper (Nilaparvata lugens). Frontiers in Plant Science Volume 14 – 2023. doi:10.3389/fpls.2023.1200014

Zhu XG, Long SP, Ort DR (2010) Improving photosynthetic efficiency for greater yield. Annual Review of Plant Biology 61 (1):235–261. doi:10.1146/annurev-arplant-042809-112206

