## Supplementary Methods and Figures for "Complete C_4_ biochemical pathway installation confers field yield gains in transgenic rice"

Correspondence email florence.danila@anu.edu.au


#### SUPPLEMENTARY METHODS

##### Generation of crosses

To generate the 5sxME lines, 5 stack line 29 (5s, Ermakova et al. 2020) was crossed to dTALE-STAP ME that expressed the synthetic designer transcription activator-like effectors 1 (dTALE1) under *Zoysia japonica PHOSPHOENOLPYRUVATE CARBOXYKINASE* (*ZjPCK*) promoter and cognate synthetic TALE-activated promoter (STAP) 1.45 driving the expression of *Zea mays MALIC ENZYME* (*Zm*ME) with synthetic introns, 5’ KOZAK sequence and 3’ UTR and STAP1.1 driving the expression of β-glucuronidase (GUS) coding sequence (Fig. 1). Crossing was performed by manual emasculation of the developing florets according to Baccolini et al. (2026). F1 seeds were germinated on clear magenta boxes containing solid MS medium supplemented with 50 mg/L of hygromycin for 2-3 weeks at 25 $^oC$ (16 h light/8 h dark cycle). Seedlings were moved to soil in the controlled environment chamber as above. F1 plants were first genotyped to select for successful crosses and then screened for presence of the five $C_4$ genes based on transcript and protein expression. Selected F1 plants were selfed and homozygous F2 plants based on hygromycin phosphotransferase (*hpt*) gene copy number by digital droplet PCR (ddPCR) (IDna Genetics Ltd. Norwich) were selected.

##### Genotyping and transcript detection

Leaf discs were collected from the mid-distal leaf blade portion of the youngest fully expanded leaf from the central shoot of 4-week-old rice plants, frozen in liquid $N_2$ and stored at minus 80 $^oC$. Frozen samples were homogenised using a Qiagen TissueLyser II (Qiagen, Venlo, The Netherlands). DNA and RNA were extracted using an RNeasy Plant Mini Kit (Qiagen, Venlo, The Netherlands) and used for genotyping. For RT-PCR, DNA from the extract was removed using an Ambion TURBO DNA free kit (Thermo Fisher Scientific, Tewksbury, MA) and RNA quality was determined using a NanoDrop (Thermo Fisher Scientific, Tewksbury, MA). One microgram of RNA was reverse transcribed into cDNA using SuperScript™ III Reverse Transcriptase (Thermo Fisher Scientific, Tewksbury, MA). PCR was performed on a T100™ Thermal Cycler (Bio-Rad, Singapore) using GoTaq® Green Master Mix (Promega, Australia). Primer pairs were designed using Primer3 in Geneious R9.1.1 (https://www.geneious.com).

For genotyping, two primer pairs were used:

5’-CGTCATACAAGCCGGCAATG & 5’-TGTGCTTCCAGACTCTGCAG (5s);

5’- GCCGTTCACCTCCATCAGAA & 5’-TTGATTTCACGGGTTGGGGT (dTALE-STAP ME).

For RT-PCR, six primer pairs were used, five for each of the maize $C_4$ genes and one for the housekeeping gene, elongation factor 1 alpha (EF1α):

5’-CGTCATACAAGCCGGCAATG & 5’-TGTGCTTCCAGACTCTGCAG (*Zm*PEPC);

5’-GAATCCCAGAGCATCCCGAG & 5’-GTGCAGGACAGGGAAACGTA (*Zm*PPDK);

5’-GCCCCTCTCGGCCGC & 5’-CACCTTCGAGGGCTTGAAACG (*Zm*MDH);

5’-GCCGAGCAGACCTACTTGTT & 5’-GTTGCGGTACACCGGCG (ZmME);

5’-CATTCACCGTCCGCAACATC & 5’-AGGCGAACACCATGTACCTG (*Zm*CA);

5’-TCTTCCTGGTGACAACGTCG & 5’-TGGGCTTGGTGGGAATCATC (EF1α).

Amplicons were visualised on 1% agarose gels following electrophoresis.

#### Protein detection on blots

Leaf discs of about 0.4 $cm^2$ were collected from the mid-distal region of the youngest fully expanded leaves of 4-week-old plants, immediately frozen in liquid $N_2$ and kept at minus 80 °C. Leaf discs were homogenized in ice-cold extraction buffer containing 50 mM 4-(2-Hydroxyethyl)-1-piperazinepropanesulphonic acid-NaOH pH 7.8, 5 mM of $MgCl_2$,2 mM of ethylenediaminetetraacetic acid (EDTA), 5 mM of dithiothreitol, 1% (v/v) polyvinylpolypyrrolidone, 0.1% (v/v) Triton X-100, and 1% (v/v) protease inhibitor cocktail (P9599; Sigma, St Louis, Missouri, US). Protein extracts were supplemented with 2% (w/v) sodium dodecyl sulphate and incubated at 65 °C for 10 min before being separated by SDS-PAGE, blotted and probed with specific antibodies against *Zm*PEPC (1:10 000 dilution; Karki et al. 2020), *Zm*PPDK (1:20 000 dilution; Danila et al. 2022), *Zm*MDH (1:5000 dilution; Danila et al. 2022), *Zm*ME (1:5000 dilution; Sonawane et al. 2018), and AcV5 tag (ab49581, Abcam, Cambridge, UK; 1:10 000 dilution) as in Ermakova *et al.* (2020).

#### Protein detection by immunolocalisation

For fluorescent immunodetection of proteins, leaf tissue was cut directly into fixing solution (4% paraformaldehyde, 0.2% glutaraldehyde, 0.01% Tween-20, 25 mM sodium phosphate buffer, pH 7.2) and vacuum-infiltrated until the tissue sank. Tissues were transferred into fresh fixative solution and incubated for 3–4h at 4 °C. After rinsing in 25 mM sodium phosphate buffer, thin leaf sections were hand-cut using a razor blade and placed into blocking solution (20 mM of 2-amino-2-(hydroxymethyl)-1,3propanediol, 154 mM of NaCl, 0.1% Tween 20, 3% dried milk powder). Sections were incubated overnight with primary antibody in blocking solution: *Zm*PEPC (1:1000 dilution; Karki et al. 2020), *Zm*PPDK (1:100 dilution; Danila et al. 2022), *Zm*MDH (1:100 dilution; Danila et al. 2022), *Zm*ME (1:100 dilution; Sonawane et al. 2018), and AcV5 tag (ab49581, Abcam, Cambridge, UK; 1:100 dilution). For visualisation, sections were incubated with 1:200 dilution AlexaFluor 488-conjugated goat anti-rabbit antibody (A-11070; Thermo Fisher Scientific, Waltham, Massachusetts, US) (for AcV5: 1:200 dilution AlexaFluor 488-conjugated goat anti-mouse antibody; ab150117, Abcam, Cambridge, UK) for 2 h in the dark and treated for 5 min with 0.05% calcofluor white to stain cell walls. Sections were examined with an LSM780 UV-NLO (Zeiss, Oberkochen, Germany) confocal microscope and fluorescence signal was collected at 546–600 nm for Alexa Fluor 488 (excitation 488 nm), 434–445 nm for cell walls (excitation 405 nm) and 650–742 nm for chlorophyll autofluorescence (excitation 633 nm). Images were processed using ImageJ software (National Institutes of Health).

### SUPPLEMENTARY FIGURES

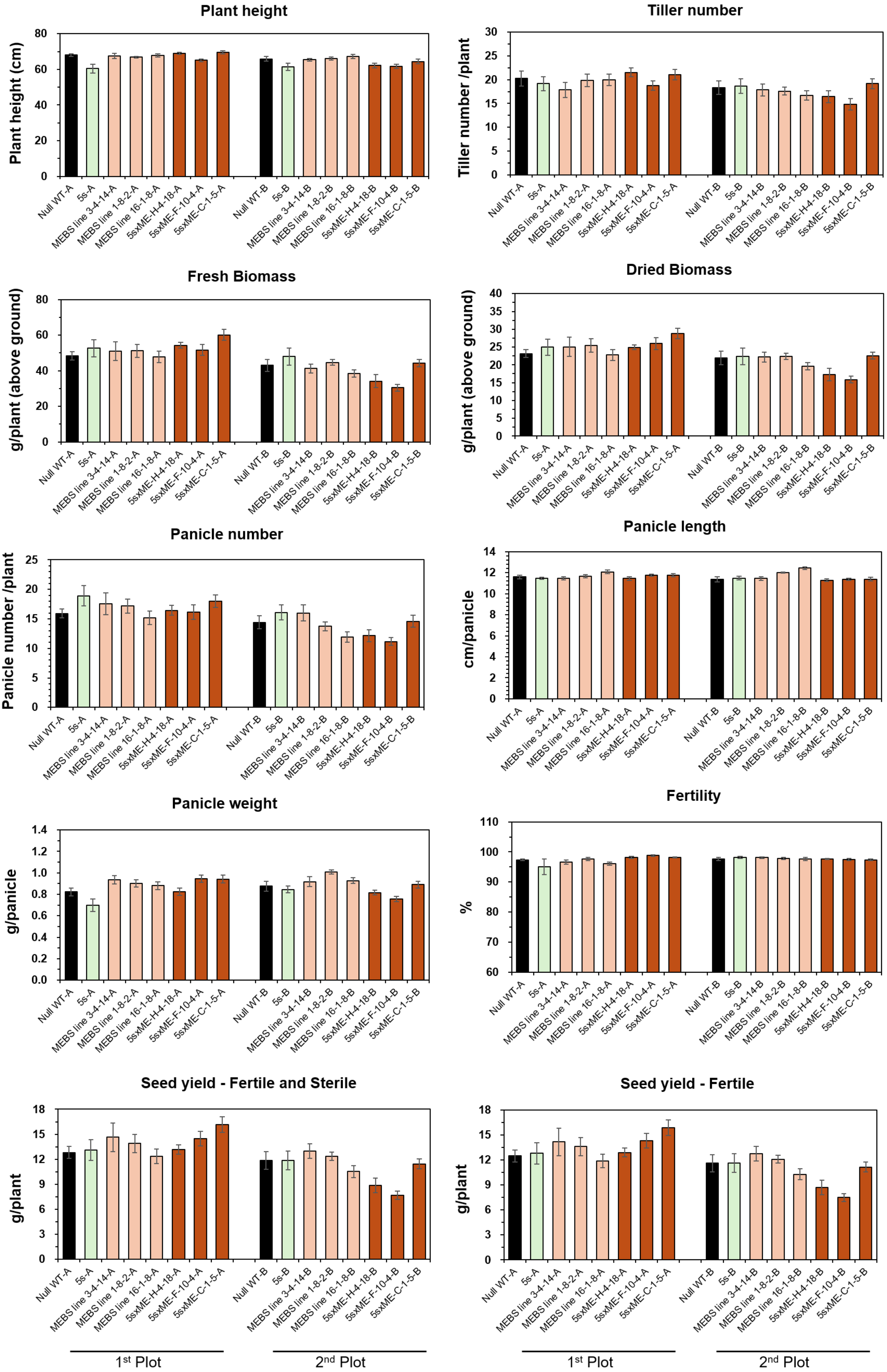

**Supplementary Figure 1. Phenotyping and yield trait measurements of wildtype and transgenic rice lines in the field.** Season 1 field trial, August - November 2024. Null WT, wildtype; 5s, parental rice line expressing the five key $C_4$ enzymes from maize (Ermakova et al. 2020); $ME_{BS}$, represents parental rice lines (line 1, 3 and 16) expressing high abundance of NADP-ME in the bundle sheath chloroplast; $5sxME_{BS}$, represents the corresponding crosses (line F, C and H) between the parental lines, respectively. Bars show mean values from12 biological replicates per plot. Plant height was measured at 79 days after seed imbibition (DAI). All remaining traits were measured at 92 DAI.

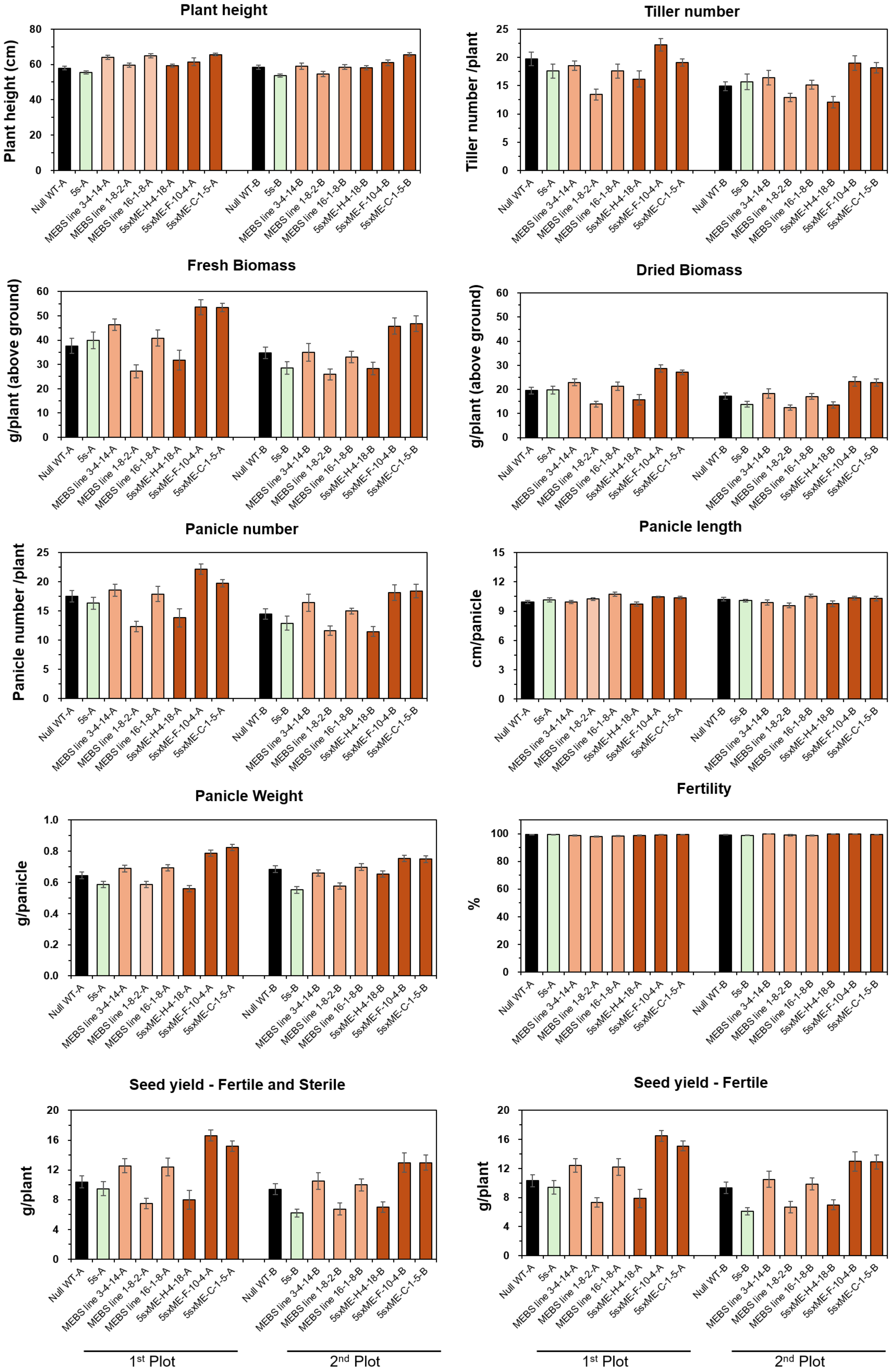

Plant height
Plant height (cm)
0 20 40 60 80
Null WT-A
5s-A
MEBS line 3-4-14-A
MEBS line 1-8-2-A
MEBS line 16-1-8-A
5sxME-H-4-18-A
5sxME-F-10-4-A
5sxME-C-1-5-A
Null WT-B
5s-B
MEBS line 3-4-14-B
MEBS line 1-8-2-B
MEBS line 16-1-8-B
5sxME-H-4-18-B
5sxME-F-10-4-B
5sxME-C-1-5-B

Tiller number
Tiller number /plant
0 5 10 15 20 25
Null WT-A
5s-A
MEBS line 3-4-14-A
MEBS line 1-8-2-A
MEBS line 16-1-8-A
5sxME-H-4-18-A
5sxME-F-10-4-A
5sxME-C-1-5-A
Null WT-B
5s-B
MEBS line 3-4-14-B
MEBS line 1-8-2-B
MEBS line 16-1-8-B
5sxME-H-4-18-B
5sxME-F-10-4-B
5sxME-C-1-5-B

Fresh Biomass
g/plant (above ground)
0 10 20 30 40 50 60
Null WT-A
5s-A
MEBS line 3-4-14-A
MEBS line 1-8-2-A
MEBS line 16-1-8-A
5sxME-H-4-18-A
5sxME-F-10-4-A
5sxME-C-1-5-A
Null WT-B
5s-B
MEBS line 3-4-14-B
MEBS line 1-8-2-B
MEBS line 16-1-8-B
5sxME-H-4-18-B
5sxME-F-10-4-B
5sxME-C-1-5-B

Dried Biomass
g/plant (above ground)
0 10 20 30 40 50 60
Null WT-A
5s-A
MEBS line 3-4-14-A
MEBS line 1-8-2-A
MEBS line 16-1-8-A
5sxME-H-4-18-A
5sxME-F-10-4-A
5sxME-C-1-5-A
Null WT-B
5s-B
MEBS line 3-4-14-B
MEBS line 1-8-2-B
MEBS line 16-1-8-B
5sxME-H-4-18-B
5sxME-F-10-4-B
5sxME-C-1-5-B

Panicle number
Panicle number /plant
0 5 10 15 20 25
Null WT-A
5s-A
MEBS line 3-4-14-A
MEBS line 1-8-2-A
MEBS line 16-1-8-A
5sxME-H-4-18-A
5sxME-F-10-4-A
5sxME-C-1-5-A
Null WT-B
5s-B
MEBS line 3-4-14-B
MEBS line 1-8-2-B
MEBS line 16-1-8-B
5sxME-H-4-18-B
5sxME-F-10-4-B
5sxME-C-1-5-B

Panicle length
cm/panicle
0 3 6 9 12 15
Null WT-A
5s-A
MEBS line 3-4-14-A
MEBS line 1-8-2-A
MEBS line 16-1-8-A
5sxME-H-4-18-A
5sxME-F-10-4-A
5sxME-C-1-5-A
Null WT-B
5s-B
MEBS line 3-4-14-B
MEBS line 1-8-2-B
MEBS line 16-1-8-B
5sxME-H-4-18-B
5sxME-F-10-4-B
5sxME-C-1-5-B

Panicle Weight
g/panicle
0.0 0.2 0.4 0.6 0.8 1.0
Null WT-A
5s-A
MEBS line 3-4-14-A
MEBS line 1-8-2-A
MEBS line 16-1-8-A
5sxME-H-4-18-A
5sxME-F-10-4-A
5sxME-C-1-5-A
Null WT-B
5s-B
MEBS line 3-4-14-B
MEBS line 1-8-2-B
MEBS line 16-1-8-B
5sxME-H-4-18-B
5sxME-F-10-4-B
5sxME-C-1-5-B

Fertility
%
0 20 40 60 80 100
Null WT-A
5s-A
MEBS line 3-4-14-A
MEBS line 1-8-2-A
MEBS line 16-1-8-A
5sxME-H-4-18-A
5sxME-F-10-4-A
5sxME-C-1-5-A
Null WT-B
5s-B
MEBS line 3-4-14-B
MEBS line 1-8-2-B
MEBS line 16-1-8-B
5sxME-H-4-18-B
5sxME-F-10-4-B
5sxME-C-1-5-B

Seed yield - Fertile and Sterile
g/plant
0 4 8 12 16 20
Null WT-A
5s-A
MEBS line 3-4-14-A
MEBS line 1-8-2-A
MEBS line 16-1-8-A
5sxME-H-4-18-A
5sxME-F-10-4-A
5sxME-C-1-5-A
Null WT-B
5s-B
MEBS line 3-4-14-B
MEBS line 1-8-2-B
MEBS line 16-1-8-B
5sxME-H-4-18-B
5sxME-F-10-4-B
5sxME-C-1-5-B
$1^{st}$ Plot
$2^{nd}$ Plot

Seed yield - Fertile
g/plant
0 4 8 12 16 20
Null WT-A
5s-A
MEBS line 3-4-14-A
MEBS line 1-8-2-A
MEBS line 16-1-8-A
5sxME-H-4-18-A
5sxME-F-10-4-A
5sxME-C-1-5-A
Null WT-B
5s-B
MEBS line 3-4-14-B
MEBS line 1-8-2-B
MEBS line 16-1-8-B
5sxME-H-4-18-B
5sxME-F-10-4-B
5sxME-C-1-5-B
$1^{st}$ Plot
$2^{nd}$ Plot

**Supplementary Figure 2. Phenotyping and yield trait measurements of wildtype and transgenic rice lines in the field.** Season 2 field trial, July – October 2025. Null WT, wildtype; 5s, parental rice line expressing the five key $C_4$ enzymes from maize (Ermakova et al. 2020); $ME_{BS}$, represents parental rice lines (line 1, 3 and 16) expressing high abundance of NADP-ME in the bundle sheath chloroplast; $5sxME_{BS}$, represents the corresponding crosses (line F, C and H) between the parental lines, respectively. Bars show mean values from12 biological replicates per plot. Plant height was measured at 79 days after seed imbibition (DAI). All remaining traits were measured at 92 DAI.

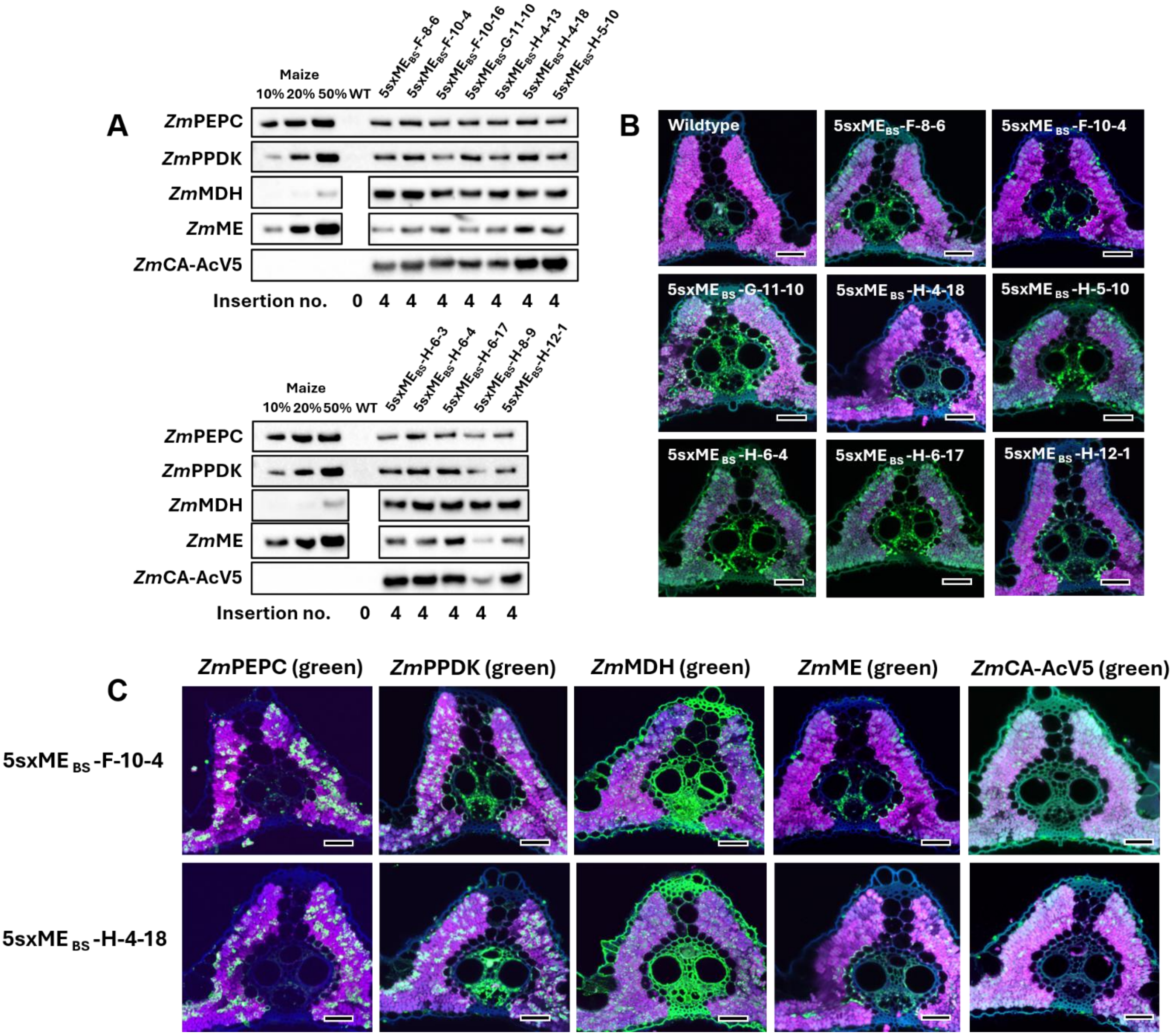


**Supplementary Figure 3. Immunodetection of $C_4$ enzymes from *Zea mays* (*Zm*) in homozygous $5sxME_{BS}$ rice plants.** Plants are the progeny (F2) of selected plants from Figure S5C. PEPC, phosphoenolpyruvate carboxylase; PPDK, pyruvate orthophosphate dikinase; MDH, malate dehydrogenase; ME, malic enzyme; CA, carbonic anhydrase. (**A**) $C_4$ enzymes detected by immunoblotting of leaf protein extracts with specific antibodies (for CA, antibody against the AcV5 epitope tag was used). A dilution series of *Z. mays* (maize) wildtype leaf protein extract was used for a relative comparison of protein abundances between maize and rice. Insertion no. corresponds to the hygromycin phosphotransferase gene (*hpt*) copy number in the plant. (B) Immunolocalisation of ME (green). (C) Immunolocalisation of $C_4$ enzymes showing correct cell-specific expression in $5sxME_{BS}$ F-10-4 and H-4-18 plants, which were used in this study in addition to 5sxME C-1-5 from Baccolini et al. (2026). In (**B**) and (**C**), chloroplasts are in magenta and cell wall in blue. Bars = 20 µm.

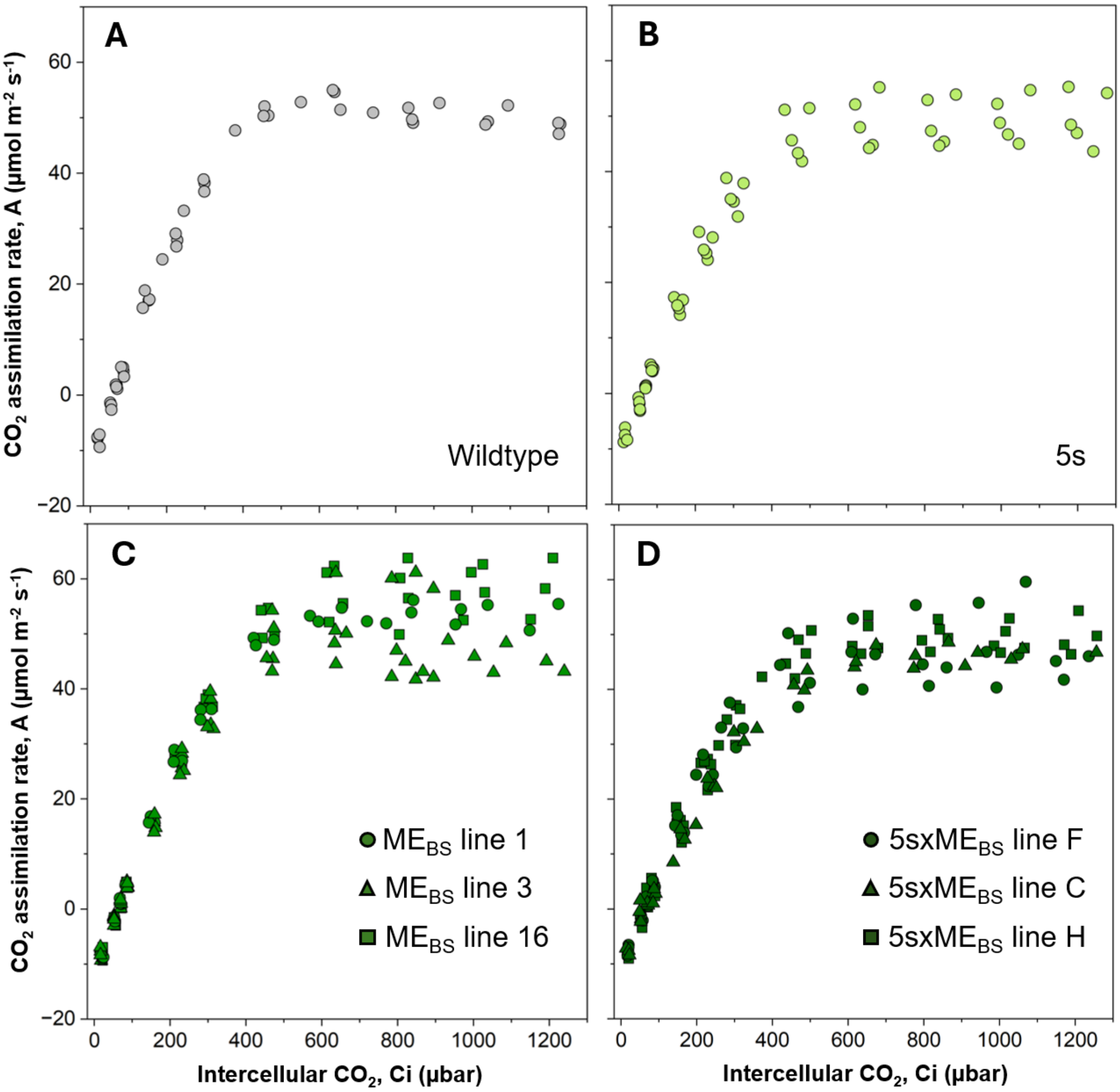


**Supplementary Figure 4. Net $CO_2$ assimilation rate of glasshouse-grown wildtype and transgenic rice lines over a range of intercellular $CO_2$ partial pressures. (A)** Wildtype, **(B)** parental line 5s, **(C)** parental $ME_{BS}$ (ME-1, 3 and 16) and corresponding **(D)** 5sx$ME_{BS}$ crosses (F, C and H) were measured. Measurements were made on the youngest fully expanded leaf at irradiance of 1500 µmol $m^{-2}$ $s^{-1}$, leaf temperature of 25°C, and 21% $O_2$ concentration, n = 3 to 5 biological replicates per line.

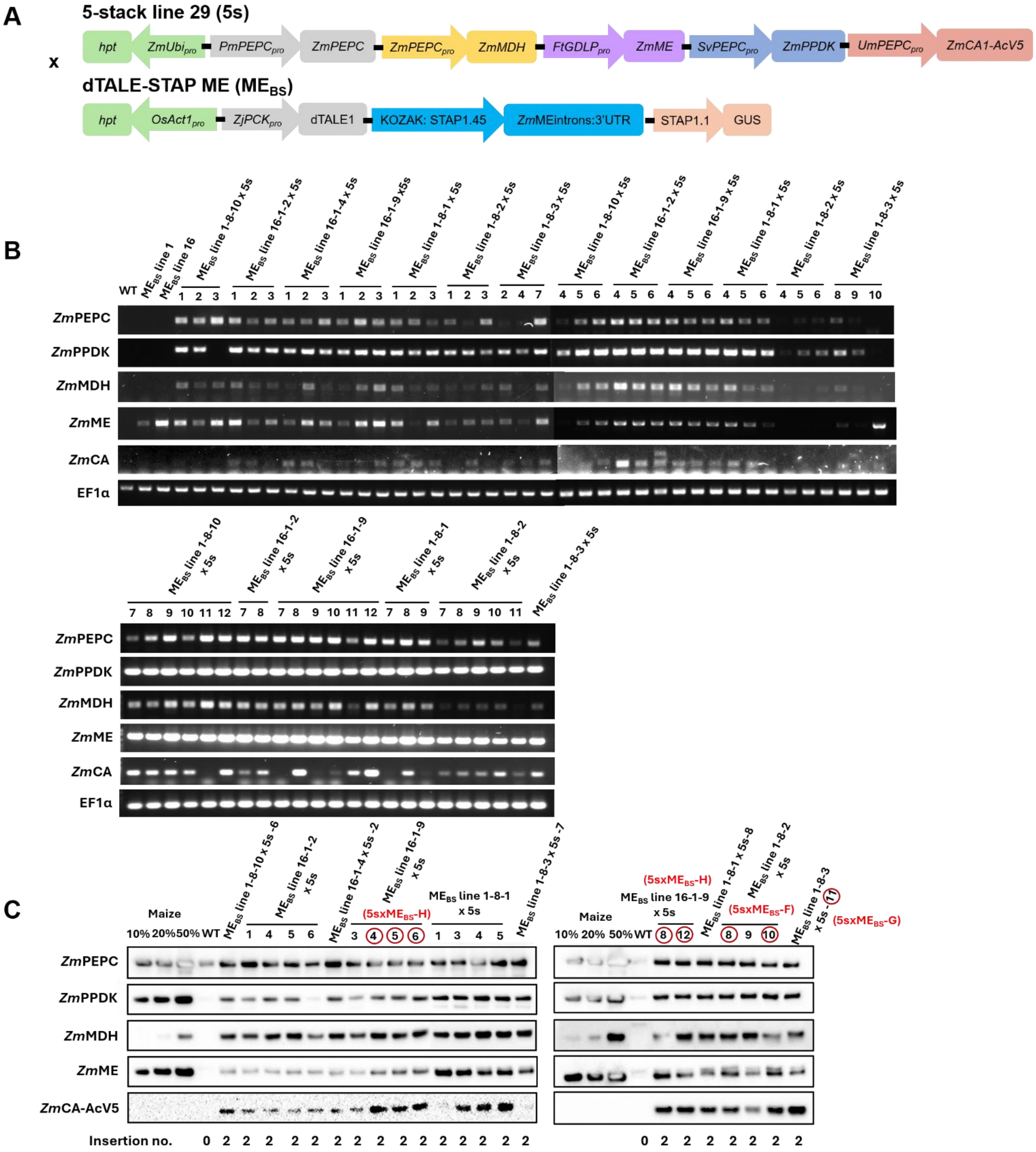



**Supplementary Figure 5. Molecular screening of 5sxME$_{BS}$ F1 rice plants.** (**A**) Schematics of gene constructs in parental lines, 5 stack line 29 (5s, Ermakova et al. 2020) and dTALE-STAP ME line with strong malic enzyme (ME) expression in bundle sheath chloroplasts (ME$_{BS}$, Baccolini et al. 2026), used for crossing to generate additional 5sxME$_{BS}$ F1 rice plants in this study. (**B**) Screening of F1 crosses to confirm the presence of gene transcripts encoding the five key $C_4$ enzymes, phosphoenolpyruvate carboxylase (PEPC), pyruvate orthophosphate dikinase (PPDK), malate dehydrogenase (MDH), ME and carbonic anhydrase (CA) from *Zea mays* (*Zm*). The rice gene encoding for elongation factor 1 alpha (EF1α) was used as a positive control. (**C**) Five key $C_4$ enzymes detected in leaf protein extract by immunoblotting with specific antibodies (for CA, antibody against the AcV5 epitope tag was used) in selected 5sxME$_{BS}$ F1 plants. A dilution series of *Z. mays* (maize) wildtype leaf protein extract was used for a relative comparison of protein abundances between maize and rice. F1 plants used to generate the homozygous F2 plants in Figure S3 are circled in red. Insertion no. corresponds to the hygromycin phosphotransferase gene (*hpt*) copy number in each plant.

### REFERENCES


Baccolini C, Arrivault S, Danila F, Ermakova M, Ishihara H, Feil R, Yalamanchili K, Langdale JA, von Caemmerer S, Furbank RT, Stitt M, Lunn JE (2026) $C_4$ photosynthetic pathway fluxes in transgenic rice plants. Nature Plants. doi:10.1038/s41477-026-02430-5

Danila F, Schreiber T, Ermakova M, Hua L, Vlad D, Lo S-F, Chen Y-S, Lambret-Frotte J, Hermanns AS, Athmer B, von Caemmerer S, Yu S-M, Hibberd JM, Tissier A, Furbank RT, Kelly S, Langdale JA (2022) A single promoter-TALE system for tissue-specific and tuneable expression of multiple genes in rice. Plant Biotechnology Journal 20 (9):1786-1806. doi:https://doi.org/10.1111/pbi.13864

Ermakova M, Arrivault S, Giuliani R, Danila F, Alonso-Cantabrana H, Vlad D, Ishihara H, Feil R, Guenther M, Borghi GL, Covshoff S, Ludwig M, Cousins AB, Langdale JA, Kelly S, Lunn JE, Stitt M, von Caemmerer S, Furbank RT (2020) Installation of $C_4$ photosynthetic pathway enzymes in rice using a single construct. Plant Biotechnology Journal 19(3):575-588. doi:https://doi.org/10.1111/pbi.13487

Karki S, Lin H, Danila FR, Abu-Jamous B, Giuliani R, Emms DM, Coe RA, Covshoff S, Woodfield H, Bagunu E, Thakur V, Wanchana S, Slamet-Loedin I, Cousins AB, Hibberd JM, Kelly S, Quick WP (2020) A role for neutral variation in the evolution of $C_4$ photosynthesis. bioRxiv 2020.2005.2019.104299. doi:10.1101/2020.05.19.104299 %J bioRxiv

Sonawane BV, Sharwood RE, Whitney S, Ghannoum O (2018) Shade compromises the photosynthetic efficiency of NADP-ME less than that of PEP-CK and NAD-ME $C_4$ grasses. Journal of Experimental Botany 69 (12):3053-3068. doi:10.1093/jxb/ery129
